# Gene duplication diversifies NAR-like modules in cartilaginous fishes

**DOI:** 10.64898/2026.12.18.775379

**Authors:** Fabian Jeanne, Yuan Jiang, Giang Duy Hoang Dang, Jinhua Gong, Meiniang Wang, Haitao Xiang, Alfonso Lopez Aguilar, Nitwipa Ruangtrakool, Natascha Wosnick, Jiahai Shi

## Abstract

Gene duplication expands coding repertoires, but how genomic expansion and cellular expression together shape their diversification remains unclear. Analyses of 16 cartilaginous fish genomes, 629 bulk RNA-seq runs, and 47 single-cell RNA-seq runs linked duplicates to reproductive, sensory, and immune programs. Within this broader survey, we traced new antigen receptor (NAR)-like module expansion through duplication of individual loci and larger receptor-associated segments. Immunoglobulin NAR (IgNAR)-associated loci carried distinct upstream motifs and were preferentially expressed in B cells alongside activation-induced cytidine deaminase (AICDA). Longitudinal repertoires revealed substitutions consistent with somatic hypermutation in selected IgNAR clonotypes, and recombinant bamboo shark AICDA mutated full-length IgNAR variable-region DNA *in vitro*. These findings support a model in which duplicated genes acquire functional capacities through association with existing cellular machinery.

**Graphical abstract:** 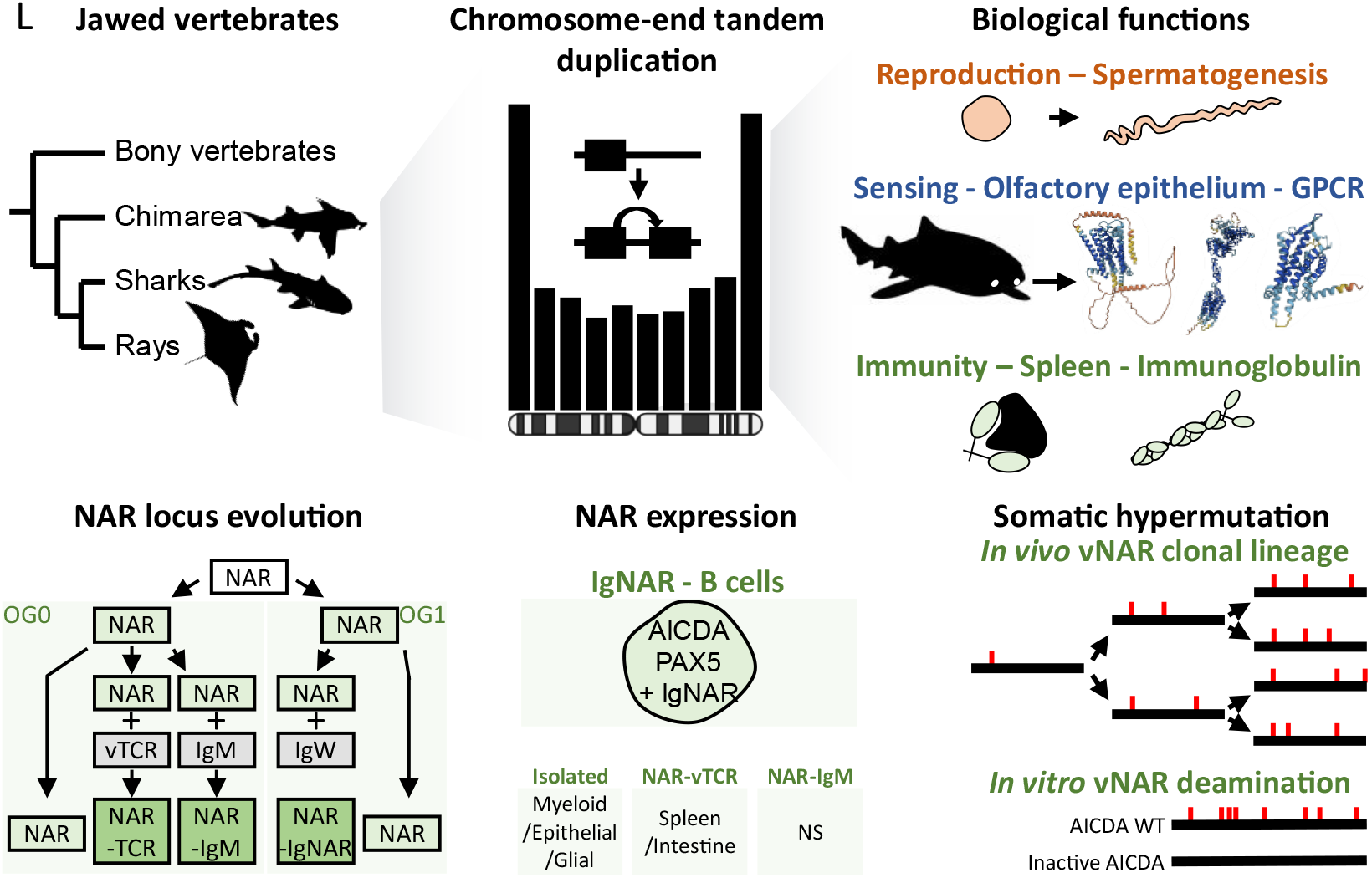

Proposed model of genomic and somatic diversification in cartilaginous fishes.

## Introduction

Gene duplication drives evolutionary innovation ^1,2^. Whole-genome and smaller-scale duplications generate copies that can differ in coding sequence, dosage, and expression ^3–6^. Such changes are prominent in chemoreceptor repertoires ^7^, testis-biased genes involved in spermatogenesis ^8^, and immunoglobulin families ^9,10^. Less is known about how duplication at different genomic scales and divergence in cellular expression together connect homologous coding modules to distinct molecular processes.

Cartilaginous fishes, including sharks, rays, and chimaeras, diverged from bony vertebrates approximately 450 million years ago ^11^, placing them at a key phylogenetic position for tracing the contribution of gene duplication to functional diversification since the emergence of jawed vertebrates. Studies of cartilaginous fishes have provided insights into the origin and evolution of the hypothalamic–pituitary–gonadal axis, lungs ^12^, and immune-cell lineages ^13^. Their diverse reproductive strategies ^14^, sensory systems ^15,16^, and distinctive adaptive immunity ^10^ offer contrasting settings in which to examine duplicate gene expression. Since the release of the first chondrichthyan genome in 2014 ^17^, expanding genomic and transcriptomic resources ^18–20^, together with single-cell and single-nucleus transcriptomic datasets ^12,13,21,22^ and proteomic datasets ^23–25^, now enable gene-family evolution to be linked to molecular expression across species, tissues, and cell types.

Here, we combined comparative genomics, tissue proteomics, and bulk and single-cell transcriptomics to relate gene duplication to cellular expression across 16 chondrichthyan genomes and 10 other chordates. Tandem duplication predominated, and duplicated genes were enriched toward chromosome termini. Using 629 bulk RNA-seq runs and 47 single-cell RNA-seq runs, together with tissue proteomics, we linked expanded gene families to reproductive, sensory, and immune expression programs. Single-cell analyses further resolved the cell populations expressing duplicated immune genes. The immune expansions included new antigen receptor (NAR)-like modules, homologous coding sequences found in immunoglobulin NAR (IgNAR) and T-cell receptors (TCRs) ^10,26,27^. These modules expanded through duplication of individual loci and larger receptor-associated segments. IgNAR-associated loci carried distinct upstream motifs and were preferentially expressed in B cells, whereas other NAR-like loci showed broader cellular expression. In B cells, IgNAR was co-expressed with activation-induced cytidine deaminase (AICDA), which initiates somatic hypermutation ^28^. Longitudinal repertoires revealed substitutions consistent with somatic hypermutation in IgNAR clonotypes. Recombinant bamboo shark AICDA mutated full-length IgNAR variable-region (vNAR) DNA *in vitro*, introducing substitutions in complementarity-determining regions (CDRs), hypervariable regions (HVs), and framework regions (FRs). These findings support a model in which cellular expression links duplicated genes to existing molecular machinery, enabling inherited IgNAR diversity to be extended by somatic diversification in B cells.

## Results

### Duplicated genes exhibit lineage-specific profiles, terminal chromosomal enrichment, and functional clustering

Across 15 chondrichthyans, duplicated genes occurred in 499 ± 29 orthogroups, comprising 2,521 ± 900 genes per species (Fig. 1A). Duplicate profiles distinguished chimaeras, sharks, and rays (Fig. S1A). Across 14 species, excluding *C. milii*, tandem duplicates predominated (1,391 ± 512 genes), followed by dispersed (406 ± 94) and proximal (215 ± 176) duplicates (Fig. 1B). More than half occurred on only 7.3 ± 2.1 of 42.6 ± 11.1 chromosomes (Fig. 1C), with 40 ± 1% localized at terminal chromosome bins (Fig. 1D), except in *N. bancroftii* and *S. torazame* (Fig. S1B). Only 16 orthogroups expanded across the 15 cartilaginous fishes (Fig. 1E), notably immunoglobulin-like, G protein–coupled receptor (GPCR), histone, and zinc-finger families (Fig. 1F). Among 606 expanded orthogroups, 210 comprised 103 immune-, 52 GPCR-, and 55 chromosome-related families (Fig. 1F), containing 2.5 ± 0.8-fold more duplicated genes across 16 chondrichthyans, after adding *S. canicula*, than in ten comparison chordates (Fig. 1G; Fig. S2A–C). Phylogenetic PCA and cumulative counts corroborated enrichment (Fig. S1C; Fig. S2D, E), while curated human and mouse ortholog comparisons supported copy-number estimates (Fig. S2F). The 210 annotated families were non-overlapping and reflected lineage-specific enrichment rather than uniform expansion across chondrichthyans.

**Fig. 1.**
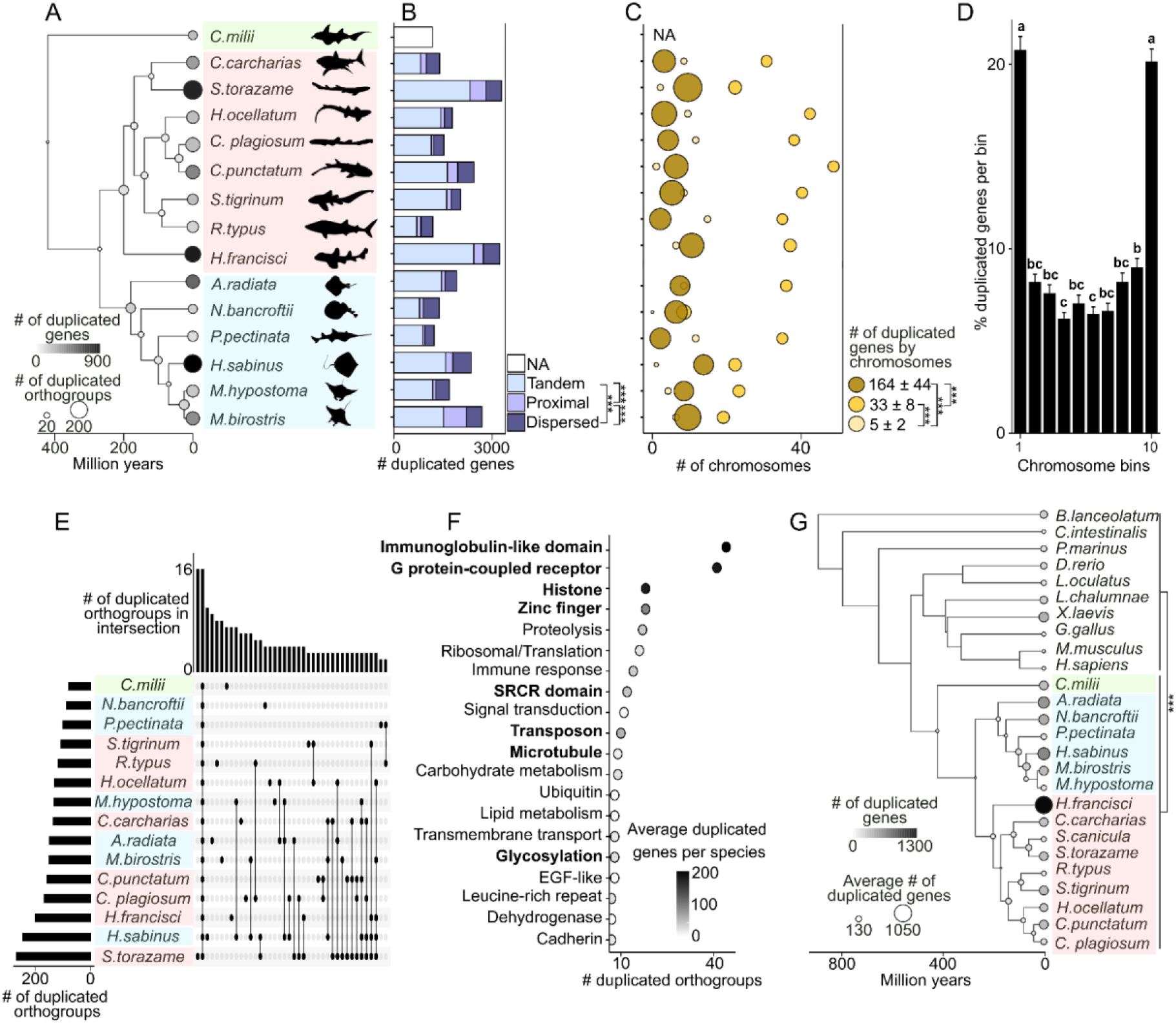
Cartilaginous fishes show lineage-specific expansion of immune, GPCR, and DNA-associated gene families. (A) The 499 ± 29 orthogroups contained 2,521 ± 900 duplicated genes per species. (B) Tandem duplicates predominated (1,391 ± 512), followed by dispersed (406 ± 94) and proximal (215 ± 176) duplicates. None was classified as WGD/segmental. (C) More than half of duplicated genes occupied 7.3 ± 2.1 of 42.6 ± 11.1 chromosomes per species. (D) Terminal chromosome bins contain 40 ± 1% of duplicated genes. (E) Sixteen orthogroups were expanded across all chondrichthyan species. (F) Prominent annotations included immunoglobulin domains, GPCRs, and histones. The annotations of the 16 orthogroups shared across all species are shown in bold. (G) The 210 immune-, GPCR-, and chromosome-related orthogroups contained 2.5 ± 0.8-fold more duplicated genes across chondrichthyans than in comparison species. Two-sided Mann–Whitney U tests used Benjamini–Hochberg correction. Values shown are means with SD, and plotted error bars represent SEM. NA, not available due to scaffold-level assembly.

### Duplicated genes are deployed in tissue-specific programs

Across six chondrichthyans, 629 RNA-seq datasets, 587 public and 42 in-house, retained tissue identity after normalization. Same-tissue profiles clustered across projects (Fig. S3A–C), and Tau-selected genes recovered expected tissue-specific GO/KEGG annotations (Fig. S4). Weighted coexpression analysis yielded 95 ± 34 modules per species (Fig. 2A), with the three richest in duplicates containing 58.4 ± 6.6% of duplicated genes (Fig. 2B). Among the duplicated-gene-enriched modules displayed, seven showed significant expression enrichment in spleen and gonad-associated epigonal tissue across six species (Fig. 2C), chiefly encoding immunoglobulin variable and constant domains (Fig. 2D). In *C. plagiosum*, these genes coexpressed with B-cell receptor (BCR)/TCR, AICDA, V(D)J, and RAG markers (Fig. S5A). Among the duplicated-gene-enriched reproductive modules displayed, three showed significant testis-biased expression (Fig. 2E) and correlations with meiotic, synaptonemal, spermatid, and flagellar markers in two catsharks (Fig. S5B). *S. canicula* proteomics localized duplicate gene proteins across mitotic, meiotic, early-, and late-spermatid zones (Fig. 2F). Galectin- and lysozyme-C-related proteins occurred throughout, the former peaking by abundance ratio in early spermatids, whereas histone-lysine methyltransferase occurred in late spermatids. Among the duplicated-gene-enriched sensory modules displayed, three showed significant tissue-specific expression enrichment in *S. tigrinum* and *S. torazame* (Fig. 2G). The *S. tigrinum* modules were enriched in olfactory epithelium and bulbs and co-expressed with olfactory GPCR markers (Fig. S5C). The 64 duplicated GPCRs in *S. tigrinum* comprised 33 olfactory receptors encompassing eight orthogroups, 21 VFTM receptors encompassing V2R26, V2R55, or calcium-sensing-receptor orthogroups, and ten muscarinic-like receptors. These orthogroups were more expanded in elasmobranchs than in other chordates and expressed specifically in *S. tigrinum* olfactory epithelium (Fig. S5D). Domain lengths, sequence identities, and AlphaFold 3 TM-scores supported classification (Fig. S5E–G). Predicted olfactory-receptor ligand pockets varied extensively relative to human experimental structures (Fig. 2H), unlike conserved VFTM and muscarinic-like pockets (Fig. S5H,I). Across four shark species, linear regression and Spearman correlation analyses revealed associations between paralogue tissue-expression-profile similarity and sequence conservation, primarily for exons and whole loci (Fig. 2I; Fig. S6A). These analyses were repeated on pooled paralogue pairs from all four species (Fig. S6B–D), with a representative *S. torazame* orthogroup illustrating the relationship between locus conservation and expression-profile similarity (Fig. S6E–G). STREME detected shared motifs within 2-kb upstream gene regions (Fig. 2J; Fig. S6H). Motif-bearing immune duplicates were enriched in epigonal tissue, spleen, and liver; sensory duplicates were enriched in gill, eye, ampullae of Lorenzini, skin, olfactory epithelium, and olfactory bulb; and reproductive duplicates were enriched in ovary, testis, and epididymis.

**Fig. 2.**
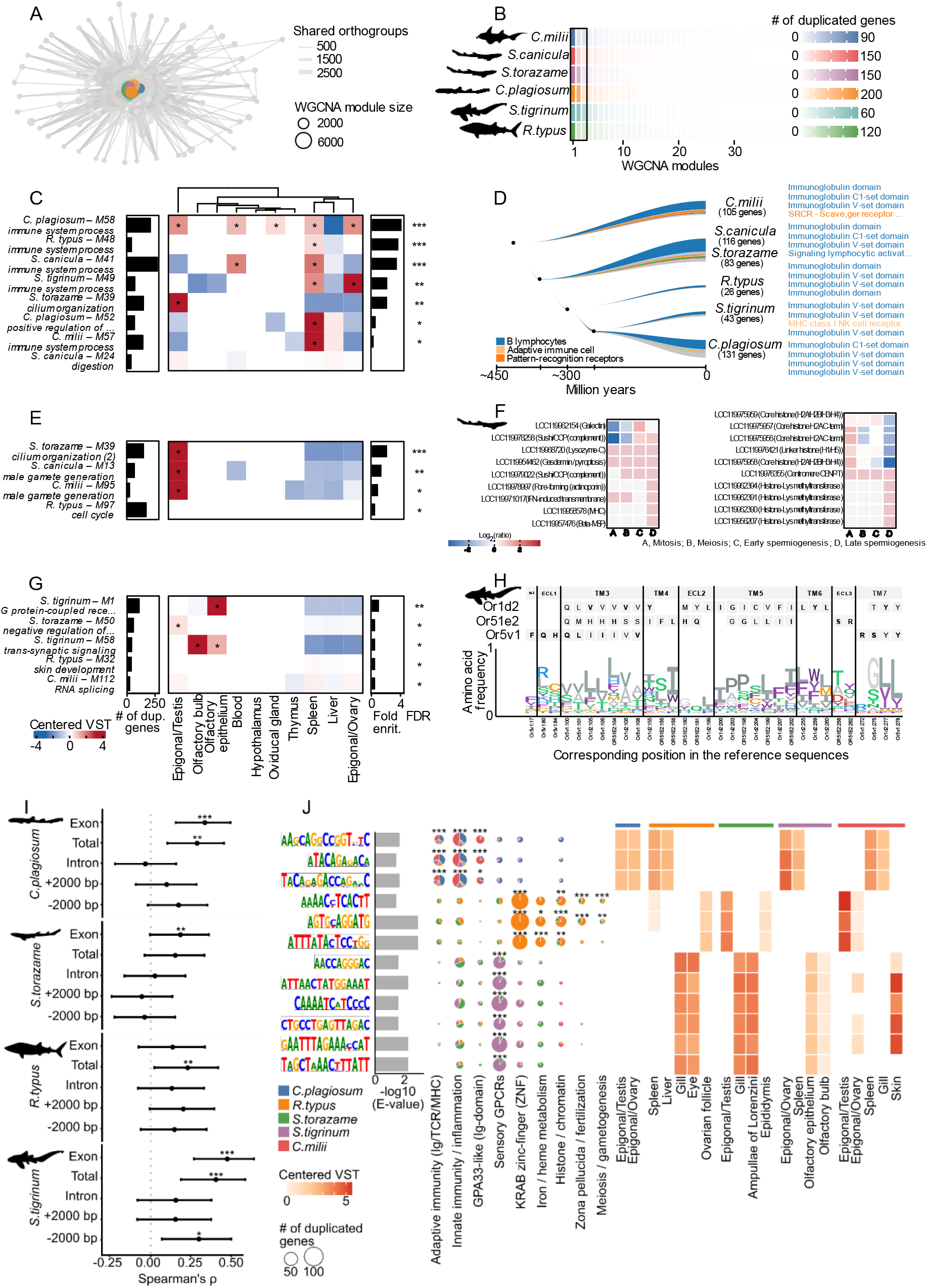
Tissue-specific expression of duplicated immune, reproductive, and sensory genes. (A) Bulk RNA-seq WGCNA identified 95 ± 34 modules per species. (B) The three modules richest in duplicates contained 58.4 ± 6.6% of duplicated genes. (C) Duplicated-gene-enriched immune modules across six species, including seven showing significant expression enrichment in spleen and epigonal tissue, and (D) containing mainly immunoglobulin variable- and constant-domain genes. (E) Duplicated-gene-enriched reproductive modules, including three showing significant testis-biased expression. (F) Published *S. canicula* proteomics mapped duplicated products across mitotic, meiotic, early- and late-spermatid zones. (G) Sensory modules were prominent in S. tigrinum olfactory epithelium and bulb. Modules enriched in duplicated genes are displayed regardless of tissue-specific expression significance; the module counts reported in the Results refer only to those showing significant tissue-specific expression enrichment. (H) Among 64 duplicated GPCRs, 33 were olfactory and predicted olfactory ligand pockets varied extensively. Module enrichment used one-sided Fisher exact tests (Benjamini–Hochberg FDR < 0.05). Indicated expression contrasts used two-sided Wilcoxon tests with Benjamini–Hochberg correction (FDR < 0.05). (I) Linear regression and Spearman analyses related tissue-expression similarity to conservation of exons and complete loci. (J) STREME identified upstream motifs in 2 kb before exon 1 (*E* < 0.05) against nonduplicated-gene backgrounds. Motif-bearing immune, sensory, and reproductive duplicates displayed corresponding tissue-biased expression.

### Single-cell expression localizes duplicated immune programs

Reanalysis of 47 *C. plagiosum* single-cell runs across 14 tissues recovered published cell identities and immune profiles (Fig. S7–S9). Higher-resolution WGCNA of the 14-tissue *C. plagiosum* single-cell atlas yielded 56 modules (Fig. 3A), including five immune-duplicate-enriched modules, with 18.8 ± 11.0 duplicates each (Fig. 3B), separating splenic and pancreatic B cells from natural killer (NK) cells, erythrocytes, and granulocytes. The annotated atlas was visualized by UMAP, and marker heatmaps supported assigned identities (Fig. S7–S9). AICDA and PAX5 co-expressed with duplicated immunoglobulin-superfamily (IgSF), BCR, and IgNAR genes in B cells of fin, intestine, gill, brain, spleen, and pancreas (Fig. 3C–E). RAG2, DNTT, UNGa, EXO1, and PRDM1a-associated duplicates lacked strong B-cell expression. Nurse-shark spleen single-nucleus analysis recovered published annotations (Fig. S9C) and five duplicate-enriched modules (Fig. S9D), including a B-cell module containing PAX5 and duplicated NAR-like loci (Fig. S9E,F). Independent RNA-FISH/RNAscope evidence previously localized AICDA and IgNAR variable-region transcripts to nurse-shark B cells (Fig. S9F).

**Fig. 3.**
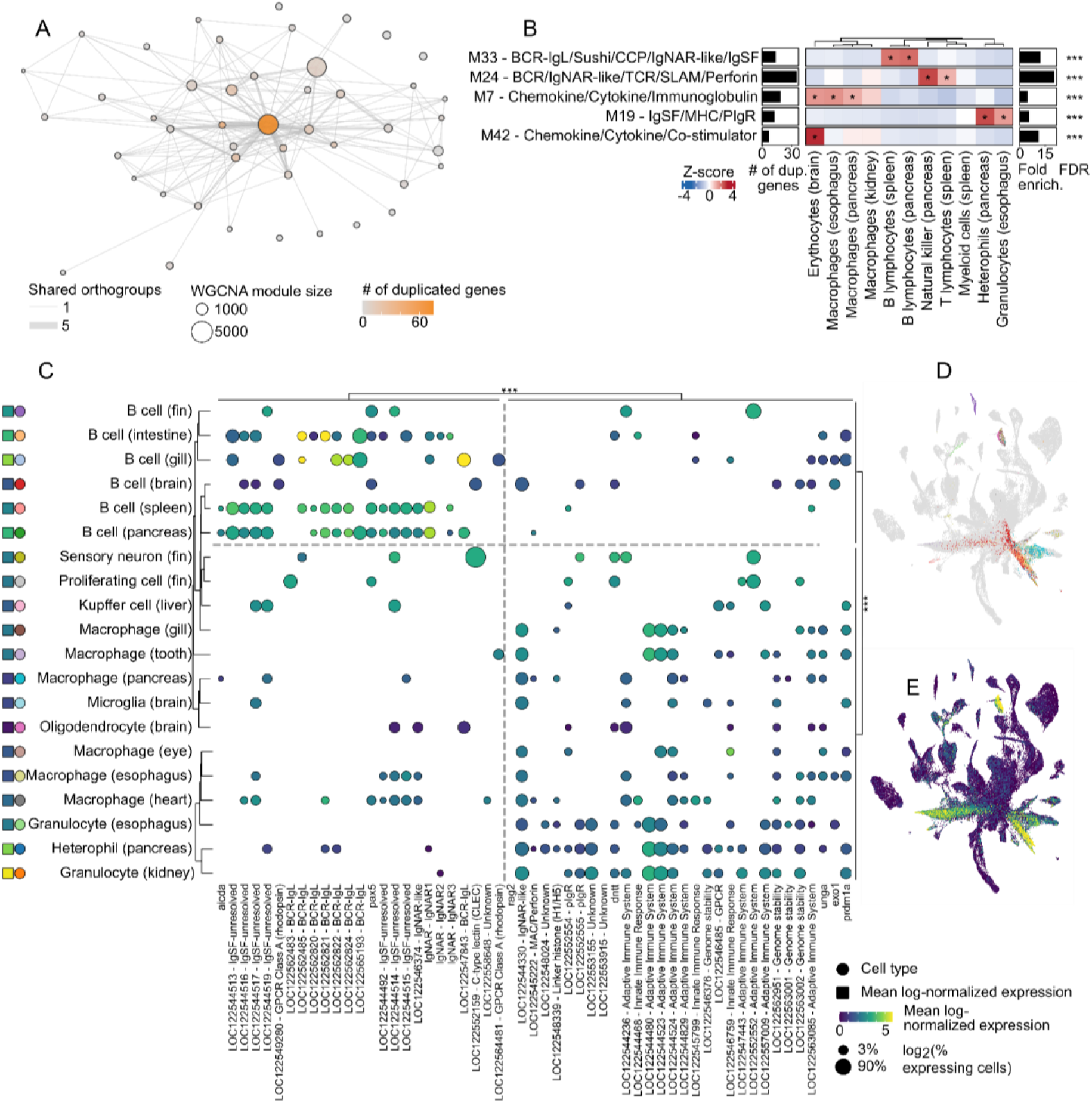
Duplicated immune genes occupy distinct cell-type transcriptional programs in *C. plagiosum*. (A) Cell-type WGCNA of published *C. plagiosum* single-cell atlases identified 56 modules, five enriched in immune-related duplicates. (B) Module expression distinguished splenic and pancreatic B cells, natural killer cells, erythrocytes, and heterophils or granulocytes. (C) Dot plot of AICDA, PAX5, RAG2, DNTT, UNGa, EXO1, and PRDM1a and their correlated duplicated genes. AICDA and PAX5 co-expressed with duplicated IgSF, BCR, and IgNAR genes in B cells from fin, intestine, gill, brain, spleen, and pancreas. The other examined programs lacked similarly strong B-cell-restricted expression and occurred across immune and nonimmune populations. (D) UMAP of the cell populations analyzed in C. (E) UMAP overlays of selected genes and normalized expression. Cell-type enrichment used one-sided Wilcoxon rank-sum tests with Benjamini–Hochberg correction. Comparisons among gene-program groups used Kruskal–Wallis tests followed by pairwise Dunn tests with Benjamini–Hochberg correction (FDR < 0.05).

### NAR-like diversification links tandem duplication, genomic remodeling, and cellular expression

Across 16 chondrichthyan genomes, 391 NAR-like loci formed two major lineages, OG0 with 17.5 ± 2.8 (mean ± SEM) loci per species, and OG1 with 4.5 ± 0.9, plus four minor orthogroups (Fig. 4A). Phylogenetic and PCA analyses distinguished both lineages from IgM and IgW. OG1 contained canonical IgNAR variable domains, whereas OG0 was previously unresolved (Fig. S10A, B). Duplications were 89% tandem, 6.7% dispersed, 0.3% proximal, and 4.0% classified as singleton, with none assigned to WGD (Fig. 4B), while 76.4 ± 8.6% were species-specific (Fig. S10C, D). All loci showed predicted V(D)J organization (Fig. S10F), with V/J recombination signal sequences (RSSs) containing conserved heptamer and nonamer motifs separated by spacers of modal lengths of 22 or 23 bp, whereas D RSSs were slightly degenerate, with spacer lengths peaking at 12 and 23 bp (Fig. S10G). Canonical cysteines were conserved while divergence centered on CDR1 and FR2 (Fig. S10E). Within ±50 kb, OG0 loci neighbored IgM constant or TCR variable domains, or neither, while OG1 neighbored IgNAR constant domains, or neither (Fig. 4A, D; Fig. S10H). Overall, 11.5% were IgNAR-associated, 7.2% IgM-associated, 13.3% TCR-associated, and 68.0% lacked these associations, hereafter termed isolated (Fig. 4C). These categories describe genomic neighborhoods. *C. milii* retained two OG1 loci without identifiable IgNAR constant domains, only one of which had transcriptional support. Three representative genomic arrangements per receptor-associated category are shown (Fig. 4D). Homologous transposable elements (TEs) sharing ≥200 bp of aligned sequence were identified at inferred duplication boundaries in 48.4% of OG1, 73.0% of OG0, and 92.6% of minor-orthogroup paralogue pairs (Fig. 4E). CR1/L2 LINEs predominated among TE-associated OG1 pairs (77.8%), whereas SINEs predominated among OG0 pairs (83.3%). Homologous TEs flanked both inferred boundaries in 33.3% of IgNAR-associated, 33.3% of IgM-associated, and 46.4% of TCR-associated cassette pairs.

**Fig. 4.**
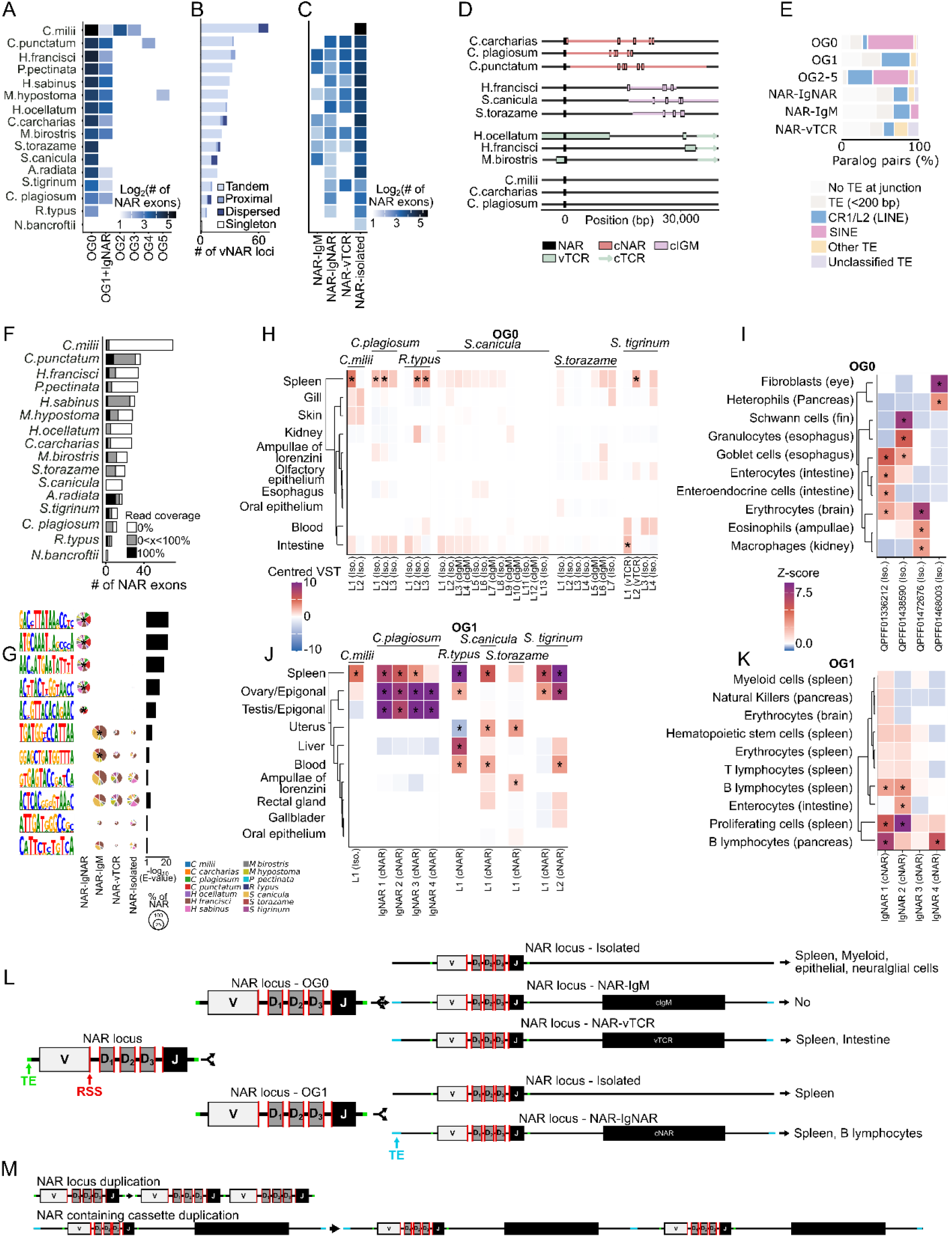
Tandem expansion, receptor remodeling, and expression divergence of the NAR-like locus family. (A) Across 16 species, 391 loci formed OG0 (17.5 ± 2.8/species), OG1 (4.5 ± 0.9/species), four minor orthogroups, while 15 remained unassigned. Values are shown as mean ± SEM. (B) Duplications were 89% tandem, 6.7% dispersed, 0.3% proximal, and 4.0% singleton, while none were WGD-derived. (C) Genomic contexts comprised IgNAR-associated (11.5%), IgM-associated (7.2%), TCR-associated (13.3%), or isolated loci (68.0%). (D) Representative loci and neighboring receptor domains within ±50 kb. (E) Homologous transposable elements (≥200 bp) occurred at inferred boundaries in OG1 (48.4%), OG0 (73.0%), and minor groups (92.6%). CR1/L2 LINEs predominated in OG1 and SINEs in OG0. Both cassette boundaries showed homologous TEs in 33.3% of IgNAR, 33.3% of IgM, and 46.4% of vTCR pairs. (F) Locus-specific RNA-seq reads (≥95% identity and length coverage) supported 38.6% of loci. (G) Upstream motifs distinguished IgNAR architectures. (H) OG0 transcripts predominated in spleen and intestine. (I) Single-cell analyses revealed broad myeloid, epithelial, and neural-glial expression. (J) OG1 expression predominated in spleen and epigonal organ. (K) For OG1, IgNAR1 and IgNAR2 expression was enriched in pancreatic and splenic B cells and splenic proliferating cells, and IgNAR4 in pancreatic B cells. (L) Proposed parsimonious model of NAR-like architectural diversification. (M) Successive tandem duplication of isolated loci and receptor-associated cassettes. Iso., isolated.

A complementary genomic-control analysis revealed enrichment of TE-family boundary signatures in OG0 (79.2%) and OG1 (63.4%) paralogue pairs relative to random same-species gene pairs (36.0%; adjusted *P* = 6 × 10^-7^ and 8 × 10^-14^, respectively), using cluster-robust logistic regression. Enrichment was also supported for IgNAR-associated and TCR-associated cassettes, whereas evidence for IgM-associated cassettes was less robust across sensitivity analyses (Fig. 4E). These patterns support expansion of individual NAR-like modules and larger receptor-associated genomic segments, with TE-associated recombination as a candidate mechanism (Fig. 4L,M). Across 848 RNA-seq datasets, 806 public and 42 in-house, 38.6% of loci had locus-specific transcriptional support, requiring at least one read aligned at ≥95% identity across ≥95% of its length (Fig. 4F; Fig. S10I). Upstream 2-kb motifs distinguished IgNAR-associated from TCR-associated, IgM-associated, and isolated loci (Fig. 4G). Across six species, OG0 transcripts were detected predominantly in spleen and intestine (Fig. 4H). At single-cell resolution in *C. plagiosum*, OG0 expression was distributed across heterophils, granulocytes, eosinophils, macrophages and other myeloid cells, erythrocytes, goblet and enterocyte lineages, Schwann cells, and other stromal or neural-glial populations (Fig. 4I). OG1 IgNAR-associated locus expression favored the spleen and epigonal organ (Fig. 4J) and B cells (Fig. 4K). Of the two isolated *C. milii* OG1 loci, only one was spleen-specific, despite both lacking associated IgNAR constant domains. Unlike the distinct IgNAR-associated regulatory signature, upstream motifs did not comparably separate the three other categories. *C. plagiosum* IgNAR1 and IgNAR2 expressions peaked in pancreatic B cells and splenic B and proliferating cells, and IgNAR4 in pancreatic B cells, while IgNAR3 showed no significant displayed-population enrichment.

### Longitudinal IgNAR repertoires reveal clonal vNAR diversification

Longitudinal peripheral blood mononuclear cell (PBMC) repertoires from GFP-immunized bamboo sharks (10) showed maximal variability in CDR3 along with lower variability in HV and FR regions (Fig. 5A). Nucleotide variability at cytosine and guanine positions within WRC and AGCT motifs was concentrated in CDR3 across vNAR1–3, with an additional signal in FR1 of vNAR3, but did not exceed variability at non-hotspot C/G positions across the repertoire (Fig. 5B). AGCT variability was enriched in C-to-T and G-to-A transitions (Fig. 5C). In one shark, the ten persistent clonotypes selected for the largest positive slopes in V(D)J mutation frequency over sampling weeks showed increasing sequence divergence (Fig. 5D), preferentially at WRC and AGCT motifs across FR1, CDR1, FR2, HV2, and FR3a (Fig. 5E), with C-to-T and G-to-A transitions enriched at AGCT sites (Fig. 5F). Comparable patterns were observed across six immunized *C. plagiosum* (Fig. S11A). Six previously characterized GFP-binding reference vNARs with measured dissociation constants could be linked to reconstructed IgNAR1 sequence families and germline-rooted phylogenies (Fig. 5G). Their variability concentrated at WRC and AGCT motifs in CDR1, HV2, HV4, and FR4 (Fig. 5H), with AGCT G-to-T and C-to-T and WRC G-to-A and C-to-T enrichment (Fig. 5I; Fig. S11B).

**Fig. 5.**
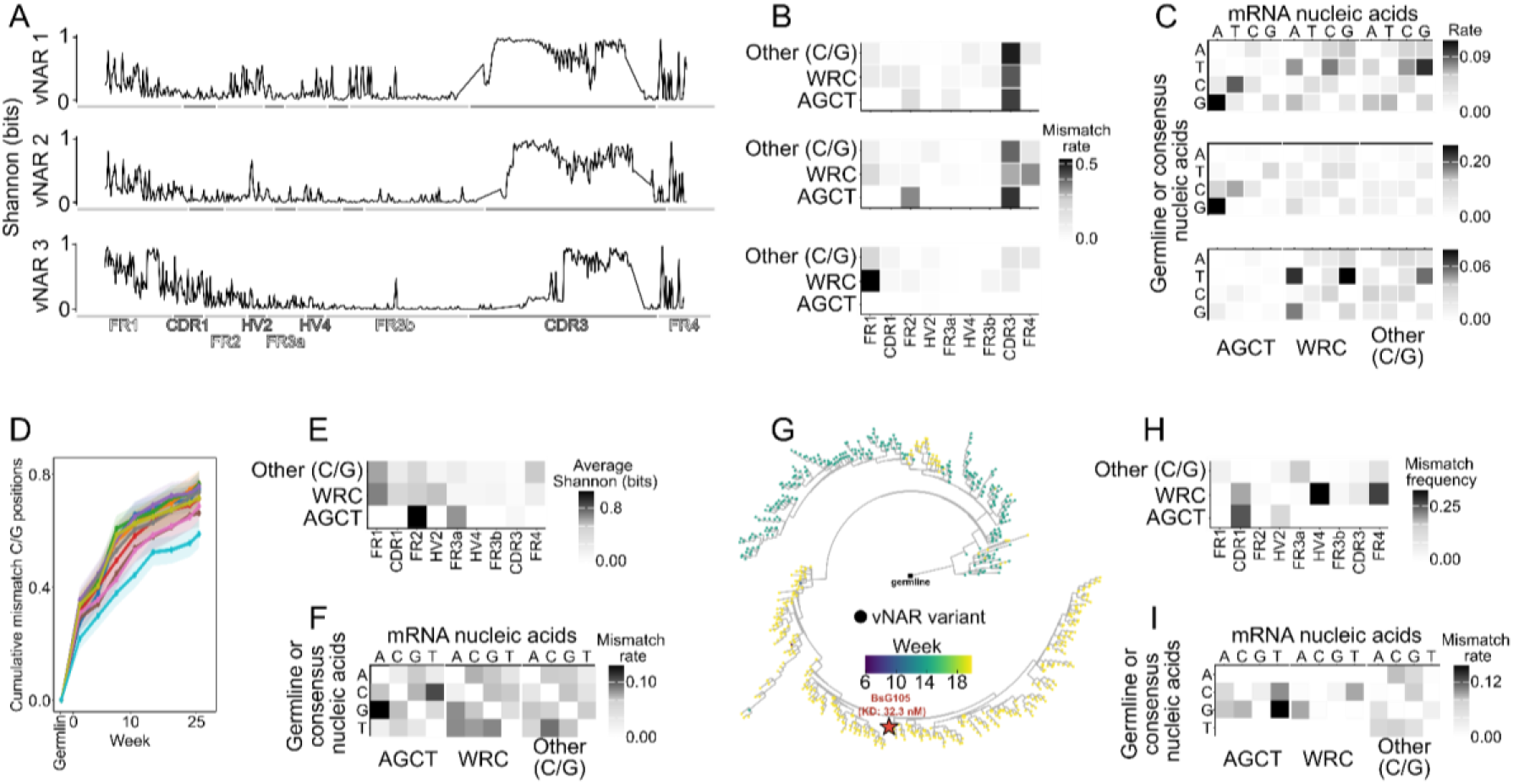
Longitudinal vNAR variation shows signatures compatible with somatic hypermutation. (A) Read-weighted Shannon entropy in *C. plagiosum* PBMC repertoires was highest in CDR3, with variation in framework (FR) and hypervariable (HV) regions. (B) Cytosine and guanine variability at WRC and AGCT motifs concentrated in CDR3 of vNAR1, 2, and 3, and FR1 of vNAR3, without exceeding repertoire-wide non-hotspot background. (C) Germline-to-transcript comparisons showed C-to-T and G-to-A enrichment at AGCT motifs. CDR3 was compared with the clonotype consensus because the germline genome lacks V(D)J recombination. (D) In one shark, ten persistent clonotypes with the steepest positive mutation-frequency slopes accumulated mismatch C/G positions over time, with previously detected positions retained at subsequent timepoints. Each colored curve represents one clonotype, with shading indicating ±1 binomial standard error calculated from the cumulative fraction of mutated C/G positions relative to the fixed number of callable C/G positions per clonotype. (E) Region-level profiles revealed preferential variability at WRC and AGCT motifs across FR1, CDR1, FR2, HV2, and FR3a in persistent clonotypes. (F) AGCT-associated substitutions were enriched for G-to-A and C-to-T transitions. In (D), curves show the cumulative fraction of distinct mismatch C/G positions detected up to each time point. The heatmap in (E) shows average Shannon entropy calculated independently at each time point, whereas (F) presents the substitution spectrum. (G) Germline-rooted maximum-likelihood phylogeny of a reconstructed clonal lineage related to a GFP-binding vNAR reference. (H) Across six reconstructed clonal lineages related to GFP-binding vNAR references with measured dissociation constants, sequence variability concentrated at WRC and AGCT motifs in CDR1, HV2, HV4, and FR4. (I) Substitution spectra were enriched for G-to-T and C-to-T at AGCT sites and G-to-A and C-to-T at WRC sites. Data were reanalyzed from Wei *et al*., 2021.

### Bamboo shark AICDA mutates IgNAR variable-region DNA *in vitro*

AICDA orthologs were recovered in most studied gnathostomes, but not in the *C. milii* genome assembly (Fig. 6A). The AICDA molecular phylogeny followed the species phylogeny (Fig. 6B). *C. plagiosum* AICDA was resolved by RACE PCR (Fig. S12A). Conservation of the L2, L4–α2, L6– α3, and L8 regions (Fig. 6C), human-like predicted AID folds (Fig. 6D), and zinc-coordinating H56/C87/C90 and catalytic E59 residues (Fig. 6E) supported structural conservation. Furthermore, 2‘-deoxycytidine docking revealed a catalysis-compatible orientation (Fig. 6F), with groove electrostatics and C4-to-zinc distances comparable to reference structures (Fig. 6G). Purified recombinant wild-type AICDA, unlike catalytically inactive E59A, deaminated a short cytosine-containing single-stranded DNA substrate (Fig. S12B,C). Activity persisted across tested salt, pH, temperature, trimethylamine N-oxide (TMAO), and urea conditions, with higher efficiency at 0 mM NaCl, pH 7.2 and 8.0, 25 and 30 °C, 1 and 2 M TMAO, and 0.25 and 0.50 M urea (Fig. 6H). On full-length vNAR1 ssDNA, wild-type but not E59A generated mutations across FR, HV, and CDR regions (Fig. 6I), reaching a maximum measured mutation frequency of 0.7% after 20 min with 200 nM AICDA (Fig. 6J). Mutations at AGCT motifs were concentrated in CDR1 and CDR3, whereas those at WRC motifs occurred across all regions except HV2, with C-to-T and complementary G-to-A substitutions predominating (Fig. 6K).

**Fig. 6.**
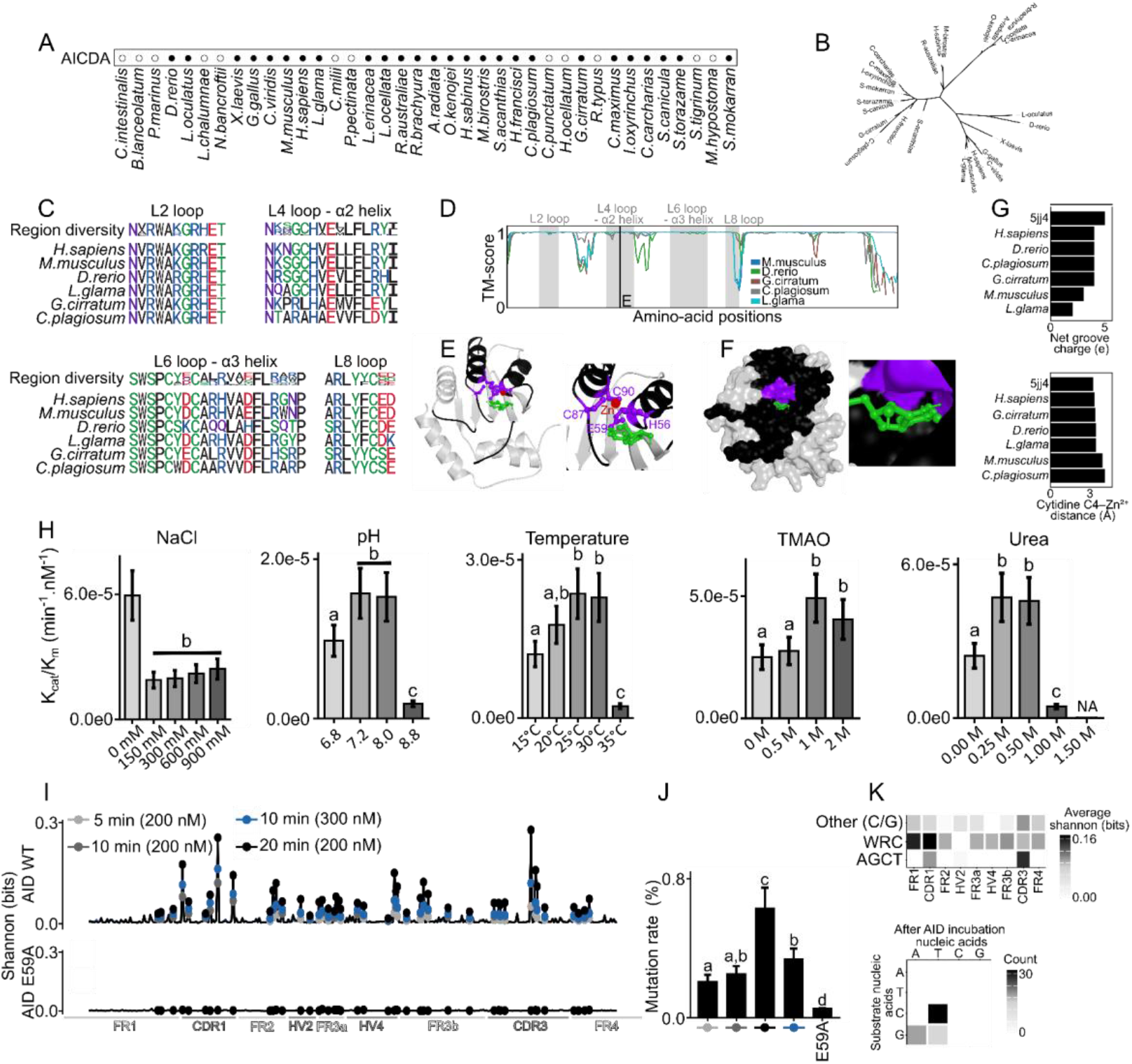
*C. plagiosum* AICDA deaminates and mutates vNAR single-stranded DNA *in vitro*. (A) Chordate AICDA orthology. None was detected in the searched *C. milii* assembly. (B) AICDA molecular phylogeny. (C) Conservation of L2, L4–α2, L6–α3, and L8 recognition and catalytic regions. (D) Predicted *C. plagiosum*, *G. cirratum*, mouse, zebrafish, and llama AICDA folds superposed on experimental human AID. (E) *C. plagiosum* catalytic pocket with H56, E59, C87, C90, and Zn²⁺. (F) Catalysis-compatible docking of 2′-deoxycytidine. (G) Substrate-groove electrostatics and deoxycytidine C4–Zn²⁺ distances versus references. (H) Recombinant C. plagiosum AICDA deamination of cytosine-containing single-stranded DNA across salt, pH, temperature, TMAO, and urea conditions. Higher activity occurred at 0 mM NaCl, pH 7.2–8.0, 25–30 °C, 1–2 M TMAO, and 0.25–0.50 M urea. Error bars represent SEM from three independently fitted replicate series (*n* = 3). Statistical comparisons used Kruskal–Wallis tests followed by Dunn’s post-hoc tests with Holm correction for multiple comparisons. (I) Wild-type AICDA mutated full-length vNAR1 across FR, HV, and CDR regions. (J) Maximum measured mutation frequency was 0.7% after 20 min with 200 nM AICDA. Statistical comparisons used two-sided Mann–Whitney U tests, with four sequencing libraries per condition (*n* = 4; two sense and two antisense). (K) AGCT-associated mutations concentrated in CDR1 and CDR3, WRC-associated positions occurred across all regions except HV2, and substitutions were dominated by C-to-T changes with complementary G-to-A. For the full-length vNAR assays (I–K), six independent enzymatic reactions were performed per condition and strand orientation (sense and antisense), pooled in two groups of three to generate two independently indexed sequencing libraries per orientation (four libraries per condition). a– d: Significance groups.

## Discussion

Integrating 16 chondrichthyan genomes, 629 bulk RNA-seq runs, and 47 single-cell RNA-seq runs, we linked lineage- and species-specific gene duplications to reproductive, sensory, and immune expression programs. NAR-like modules connect this broad pattern to a specific mechanism of diversification. Duplication expanded individual loci and larger receptor-associated segments, and the resulting loci showed distinct cellular expression patterns. IgNAR-associated loci are preferentially expressed in B cells that also express AICDA. Longitudinal repertoire changes and AICDA-mediated mutation of vNAR DNA *in vitro* support a model in which this cellular association allows inherited receptor diversity to be extended by somatic diversification.

In cartilaginous fishes, tandem duplicates are enriched toward chromosome termini, paralleling heterogeneous tandem-duplicate distributions ^29^ and recombination-prone subtelomeric regions ^30^. Exon and locus conservation correlated with expression similarity, and functional groups shared upstream motifs. Together with tissue-specific expression, these patterns suggest routes to paralogue specialization within established cellular programs ^31,32^. In *S. canicula*, proteomics localized duplicated gene products across spermatogenic stages, implicating chromatin remodeling, acrosomal function, and testicular immunity ^33–40^. In *S. tigrinum* olfactory epithelium, divergent predicted pockets in olfactory GPCR orthogroups contrasted with more conserved pockets in VFTM orthogroups. Single-cell and single-nucleus analyses identified B-cell expression of immunoglobulin-related duplicates in

*C. plagiosum* and *G. cirratum*.

Within this broader survey, NAR-like evolution combines duplication of individual loci with expansion of larger receptor-associated segments. The 391 NAR-like loci showed predicted V(D)J features and included two major CDR1/FR2-divergent lineages. One comprised isolated and IgNAR-associated loci, extending known IgNAR organization ^10^, while the other comprised isolated, IgM-associated, and TCR-associated loci, extending vNAR-containing TCR architectures ^27^. Homologous CR1/L2 LINEs and SINEs at inferred duplication boundaries are compatible with TE-associated non-allelic homologous recombination (NAHR) ^41^. Recent genomic work placed IgM, IgW, and IgNAR near T-cell receptor α/δ (TCRαδ) loci in elasmobranchs ^42^. IgNAR constant domains are related to those of IgW, historically termed IgNARC ^43,44^. *C. milii* retains a single spleen-expressed locus belonging to the IgNAR lineage but lacking associated IgNAR constant domains. This configuration is compatible with an evolutionary scenario in which isolated NAR-like variable modules preceded their association with IgW-related constant regions to form IgNAR. Recombination with IgM or TCR loci may have generated other receptor-associated architectures, although the ancestral state and order of these associations remain unresolved.

Non-IgNAR loci showed broad myeloid, epithelial, and neural-glial expression, suggesting candidate functions beyond conventional antibody production, consistent with the wider functional range of immunoglobulin domains ^45^. By contrast, IgNAR-associated loci exhibited distinct upstream sequence motifs and preferential B-cell expression. These motif differences suggest a possible regulatory basis for the contrasting expression patterns. The B-cell co-expression identified in the broader single-cell analysis, together with the published localization of AICDA and IgNAR in nurse-shark B cells ^21^, places IgNAR alongside established antibody-production and diversification machinery ^46,47^.

Analyses of persistent clonotypes and six sequence families linked to GFP-binding vNAR references identified WRC/AGCT-associated substitutions compatible with AICDA-mediated hypermutation ^48^. Recombinant *C. plagiosum* AICDA mutated full-length vNAR1 DNA *in vitro* at WRC/AGCT motifs, mainly producing C-to-T and complementary G-to-A substitutions, including framework substitutions. CDR3 diversity largely reflects V(D)J recombination ^26^, whereas AICDA-associated somatic hypermutation may generate sequence diversity contributing to antibody affinity maturation ^49^. AICDA activity varied with urea and TMAO, osmolytes relevant to elasmobranch physiology ^50,51^. Framework mutations can contribute to affinity maturation in other antibody systems ^52,53^, but their function in cartilaginous fishes needs to be established.

Duplication expanded both individual NAR-like loci and larger receptor-associated segments. We propose that B-cell expression couples the IgNAR branch to AICDA-mediated somatic diversification (Fig. 6L). This model links the functional potential of duplicated modules to the cellular machinery available where they are expressed.

## Acknowledgments

We thank Dr. Min Feng for technical support with the AICDA biochemical assays. We also thank Dr. Chinari Pawan Kumar Patro for facilitating access to high-performance computing resources at the National University of Singapore (NUS), and Dr. Shangying Chen of the Bioinformatics Core, Yong Loo Lin School of Medicine, NUS, for technical support with the MedBio computing platform. The computational work for this article was partially performed on resources of the National Supercomputing Centre, Singapore (https://www.nscc.sg).

## Author contributions

Fabian Jeanne, Conceptualization, Methodology, Software, Validation, Formal analysis, Data curation, Writing – original draft, Writing – review & editing, Visualization; Yuan Jiang, Investigation, Writing – review & editing; Giang Duy Hoang Dang, Investigation, Writing – review & editing; Jinhua Gong, Investigation, Writing – review & editing; Meiniang Wang, Investigation, Writing – review & editing; Haitao Xiang, Investigation, Writing – review & editing; Alfonso Lopez Aguilar, Resources, Writing – review & editing; Nitwipa Ruangtrakool, Resources, Writing – review & editing; Natascha Wosnick, Resources, Writing – review & editing; Jiahai Shi, Conceptualization, Methodology, Resources, Writing – original draft, Writing – review & editing, Supervision, Project administration, Funding acquisition.

## Data, code, and materials availability

Public dataset accessions are listed in the Supplementary Data workbook. Processed data and analysis code are provided in the supplementary workbooks. The original Whitespotted bamboo shark (*Chiloscyllium plagiosum*) RNA-seq data have been deposited in the NCBI Sequence Read Archive (SRA) under BioProject accession number PRJNA1548317. The original AICDA assay sequencing data have been deposited in the NCBI SRA under BioProject accession number PRJNA1548318. The original scripts developed for this study have been deposited in Zenodo and are available at https://doi.org/10.5281/zenodo.23552219. Materials generated in this study are available from the authors.

## License information

Copyright © 2026 the authors, some rights reserved; exclusive licensee American Association for the Advancement of Science. No claim to original US government works. https://www.science.org/about/science-licenses-journal-article-reuse.

## Supplementary Materials

Materials and Methods; Figs. S1 to S12; Supplementary Data and Raw Data workbooks; analysis code is available at https://doi.org/10.5281/zenodo.23552219; original *C. plagiosum* RNA-seq are available in the NCBI Sequence Read Archive (SRA) under BioProject accession number PRJNA1548317, and AICDA-assay sequencing data are available in the NCBI Sequence Read Archive (SRA) under BioProject accession number PRJNA1548318.

## Materials and Methods

### Dataset sources

This study integrated publicly available NCBI datasets and original data. Genomic analyses included 26 genomes: 16 chondrichthyans and 10 other chordates. Genome-wide orthogroup inference and duplication analyses used predicted protein sequences derived from the genome annotations of 15 chondrichthyan species. CAFE5 identified 606 orthogroups as expanded in at least one chondrichthyan. Their functional annotation subsequently identified 210 immune-, GPCR-, and DNA-related orthogroups, which were evaluated across 16 chondrichthyans and 10 additional chordates by DIAMOND reciprocal-best-hit searches. To analyze orthogroup expression profiles, we inventoried 1,491 bulk RNA-seq datasets, including 42 in-house libraries. Of these, 629 datasets (587 public and 42 in-house) from six species with cross-tissue RNA-seq coverage were retained for tissue-level transcriptomic analyses. The NAR-like family was subsequently characterized across 16 chondrichthyan genomes, and 848 datasets (806 public and 42 in-house) were used to assess its transcriptional support. For single-cell and single-nucleus transcriptomic analyses, we used the published 14-tissue *Chiloscyllium plagiosum* atlas ^12,22^ and the published *Ginglymostoma cirratum* spleen single-nucleus transcriptomic dataset ^21^. For proteomic analyses, we used the previously published dataset covering four testicular zones of *Scyliorhinus canicula* ^24^. For the *Chiloscyllium plagiosum* vNAR immune repertoire analysis, we used the published peripheral blood mononuclear cell (PBMC) repertoire sequencing dataset ^10^. The dissociation constants (K_D_) of the seven GFP-targeting vNARs were also obtained from that study. Finally, *in vitro* assays of AICDA-induced DNA mutation using recombinant *Chiloscyllium plagiosum* AICDA were performed as part of this study.

### Gene duplication analysis

Genome assemblies and associated annotations were downloaded from NCBI RefSeq for nine sharks (*Carcharodon carcharias*, *Chiloscyllium plagiosum*, *Chiloscyllium punctatum*, *Hemiscyllium ocellatum*, *Heterodontus francisci*, *Rhincodon typus*, *Scyliorhinus canicula*, *Scyliorhinus torazame*, and *Stegostoma tigrinum*), six rays (*Amblyraja radiata*, *Hypanus sabinus*, *Mobula birostris*, *Mobula hypostoma*, *Narcine bancroftii*, and *Pristis pectinata*), the chimaera *Callorhinchus milii*, seven bony vertebrates (*Danio rerio*, *Gallus gallus*, *Homo sapiens*, *Latimeria chalumnae*, *Lepisosteus oculatus*, *Mus musculus*, and *Xenopus laevis*), the cyclostome *Petromyzon marinus*, and two other chordates (*Branchiostoma lanceolatum* and *Ciona intestinalis*). Genome-wide orthogroup inference and gene-duplication analyses were first restricted to 15 chondrichthyan species. Species were selected based on chromosome-scale assemblies, predicted protein annotations, assembly completeness (≥90%) and duplicated BUSCO proportions (≤5%), except for *R. typus* with an assembly completeness of 83.2% and the scaffold-level *C. milii* assembly. Predicted protein sequences were filtered to retain the longest proteoform per gene with length ≥100 amino acids. OrthoFinder v3.1.2 was run with DIAMOND sequence searches, multiple-sequence-alignment gene trees, 32 search threads, and eight analysis threads ^54,55^. Orthogroups with no more than one gene per species were discarded. CAFE5 was run using a gamma-distributed rate model with four rate categories (-k 4), Nelder–Mead optimization, and 300 iterations, following the K=4 implementation evaluated by Mendes *et al*., 2021 ^56^. Orthogroups were considered expanded when CAFE5 reported a family-wise *P* < 0.05, and the estimated change in gene number was positive (>0) in at least one chondrichthyan species. Longest proteoforms from expanded orthogroups were annotated with InterProScan v5.72-103.0 ^57^, retrieving Pfam, PANTHER, InterPro, and Gene Ontology biological-process terms. Terms were aggregated at the orthogroup level and the most frequent term was retained. Of the expanded orthogroups, 210 with immune-, GPCR-, and DNA-related annotations were extended to *S. canicula* and the 10 additional chordates for the 26-species comparison. Orthogroup members in these species were identified by DIAMOND reciprocal-best-hit searches in --very-sensitive mode (*E*-value ≤ 1 × 10^-5^, query and subject coverage ≥50%, bitscore ≥50) ^58^. Reciprocal assignment was evaluated at the orthogroup level, retaining supported co-orthologues in one-to-many relationships for copy-number estimation. Representative expanded orthogroups were manually benchmarked against curated human and mouse annotations (Fig. S2F). Duplicated-gene counts were tested between cartilaginous fishes and the 10 other species using two-sided Mann–Whitney U tests with Benjamini–Hochberg correction. For representation of gene duplication in a phylogenetic tree, internal-node copy numbers were inferred by minimum parsimony under the stated Dollo assumption. Divergence times were taken from the literature ^59–61^. The chromosomal distribution of duplicated genes was analyzed at two levels, excluding *C. milii* due to its scaffold-level genome assembly. Within chromosomes, gene coordinates were divided into ten equal-sized segments, and duplicated-gene counts per segment were compared using Student’s t-tests. Across chromosomes, 10,000 permutations of chromosome labels were performed while preserving duplicated-gene counts to assess whether the observed concentration of duplicated genes on individual chromosomes exceeded random expectations. To classify duplication modes within expanded orthogroups, we implemented the DupGen_finder classification framework ^62^ while integrating collinearity results from the official MCScanX program ^63^. All-against-all intra-species protein searches were performed with DIAMOND ^54^, and paralogous pairs were retained at *E*-value ≤ 1 × 10^-5^, consistent with the MCScanX search scale ^63^. Paralogous pairs were sequentially classified as WGD/segmental, tandem, proximal, or dispersed. Pairs within MCScanX collinear blocks were assigned to the WGD/segmental class. For remaining pairs on the same chromosome, gene-order distance was calculated as the absolute difference between chromosome-ordered gene indices (distance 1 for adjacent genes). Tandem duplicates were defined by distances ≤10, consistent with published spacer-gene definitions ^64–66^ and allowing for rearrangements accumulated over approximately 450 million years of cartilaginous fish evolution. This threshold was supported by a sensitivity analysis showing diminishing gains and near-saturation at distance 10, with only 5.3% additional genes assigned when extended to 20. Proximal duplicates were defined by distances of 11–100 genes, consistent with published definitions of local gene neighbourhoods and paralogon windows ^64,66,67^. All remaining pairs were classified as dispersed. Among the 606 expanded orthogroups, no duplication assignments fell into the WGD/segmental class. Duplicated-gene counts were therefore compared across tandem, proximal, and dispersed classes using paired Wilcoxon signed-rank tests with Benjamini–Hochberg correction.

### Bulk RNA-seq transcriptomic analysis

For tissue-level transcriptomic analyses, 587 public bulk RNA-seq runs from 25 BioProjects and 42 libraries generated in this study were retained, totalling 629 datasets. For the original data generated in this study, 42 samples representing 22 tissue and cell categories were collected from six *C. plagiosum* individuals. The animals were captured in coastal waters near Xiamen, China, measured approximately 50–85 cm in body length, and were maintained in 23 °C seawater at the Aquatic Science Laboratory, City University of Hong Kong. All animal-related experiments were performed in accordance with protocols approved by the Department of Health of Hong Kong (Ref. No.: (18-159) in DH/SHS/8/2/5 Pt.4). The cohort comprised six adult individuals, including three females and three males. Total RNA was extracted with TRIzol ^68^. Each RNA sample was used for cDNA-library preparation, resulting in 42 original libraries spanning 22 tissue and cell categories, which were analyzed alongside the 587 public RNA-seq runs. Libraries were sequenced on a BGISEQ-500 instrument to generate 100-bp single-end reads. These original data, combined with NCBI datasets, covered *C. plagiosum*, *S. torazame*, *S. canicula*, *R. typus*, *S. tigrinum*, and *C. milii*. Bulk RNA-seq runs were processed with fastp v0.23.4 using a Phred quality threshold of 20 and a minimum retained read length of 36 bp. Adapter detection and overlap correction were applied to paired-end libraries only; single-end libraries followed the corresponding single-end workflow. MultiQC v1.21 aggregated quality-control reports. Reads were quantified against transcriptome references with Salmon v1.10.3, and transcript-level estimates were summarized to the gene level with tximport using length-scaled TPM-derived counts. Libraries with fewer than 100,000 total estimated gene counts were discarded. DESeq2 was run with an intercept-only design (∼1), followed by blind variance-stabilizing transformation. Per-gene VST values were centered by subtracting the mean across samples and then averaged by tissue or embryonic stages, yielding 12 tissues and embryonic stages for *C. milii*, 14 for *R. typus*, 23 for *S. tigrinum*, 25 for *C. plagiosum*, 38 for *S. canicula*, and 57 for *S. torazame*. This workflow was informed by the literature ^69–71^. To assess whether tissue identity was preserved after normalization of bulk RNA-seq expression profiles across BioProjects, and whether residual variation remained associated with BioProject origin, we compared Euclidean distances between expression profiles and examined tissue- and BioProject-associated structure by principal component analysis. Tissue-specific genes identified with the Tau index were tested for enrichment of expected GO and KEGG annotations. This transcriptomic analysis was followed by weighted gene co-expression network analysis (WGCNA), independently for each species in two layers. First, centred variance-stabilized expression matrices were analysed with the WGCNA R package ^72–74^. Genes with variance <0.10 were excluded. Pearson correlations were converted to unsigned adjacency values (|r|^β^). Powers from 6 to 16 were evaluated in increasing order, retaining the first reaching a scale-free topology R² ≥0.80, or the power maximizing R² otherwise (β = 6 if no fit was possible). Scale-free fit was calculated by linear regression of log_10_ frequency against log_10_ connectivity across 20 connectivity bins. Topological-overlap dissimilarity was clustered by average linkage, modules containing at least 15 genes were detected with Dynamic Tree Cut, and modules with eigengene correlations ≥0.80 were merged. For the second, higher-resolution analysis, Dynamic Tree Cut was replaced by a constant-height dendrogram cut in a custom Python implementation, using the same expression matrices and weighted networks. Cut heights from 0.99 to 0.055 were tested in 0.005 increments, and the height maximizing the number of modules with ≥15 genes was retained for each network. Modules with mean-expression-profile correlations ≥0.80 were merged. This procedure yielded approximately twice as many modules as standard WGCNA, while up to 90% of co-clustered gene pairs remained within the corresponding WGCNA modules, indicating that the higher-resolution analysis primarily subdivided existing modules. The modules obtained with this higher-resolution procedure were used for all subsequent module-level analyses and reported results. Module profiles were defined as the per-sample mean expression of member genes, and for each gene, module-profile correlation (legacy output field kME) was calculated as the Pearson correlation between its expression profile and the mean expression profile of its assigned module; unassigned genes were placed in module 0. Modules enriched in duplicated genes were identified using one-sided Fisher’s exact tests, comparing each module with all other modules of the same species (excluding module 0). *P* values were adjusted across all modules of the six species using the Benjamini–Hochberg procedure. Proteins from each module were annotated with eggNOG-mapper, and genes with module-profile correlations ≥0.50 were retained for the reported module networks. GO biological-process enrichment was assessed separately for each module using one-sided Fisher’s exact tests with Benjamini–Hochberg correction.

### Pairwise locus conservation *versus* co-expression analysis

The following pipeline was informed by the literature ^75,76^. For the duplicated gene locus conservation analysis, five genomic regions were defined for each duplicated gene copy within an orthogroup: upstream (2 kb before the transcription start site), exon (coding sequences as annotated in the GFF), intron (gene body, bounded by the first and last annotated exons, minus CDS), downstream (2 kb after the transcription termination site), and total (concatenation of all four regions). Sequences were oriented consistently in the 5‘-to-3‘ direction. Pairwise BLASTN alignments were performed between all copy pairs within each orthogroup (word_size = 7, *E*-value ≤ 1x10^-4^, minimum identity ≥ 60%, minimum length ≥ 100 bp, dust filtering enabled). For short exonic regions, a secondary sensitive BLAST pass (word_size = 6, no dust, minimum identity ≥ 50%, minimum length ≥ 20 bp) was used to recover exon-exon alignments. For each region, the number of aligned bases was determined by merging overlapping BLAST hits into non-redundant intervals. Coverage fraction was computed as the ratio of aligned bases to total region size. Weighted identity was calculated as the length-weighted average sequence identity. The final conservation score was obtained by multiplying coverage fraction by weighted identity, yielding a value between 0 and 1. For the co-expression analysis, tissue-level expression profiles were obtained from the WGCNA input data. For each gene pair, expression vectors across tissues were extracted and Spearman correlation coefficients (*ρ*) were computed. Pair-level metrics were aggregated to the orthogroup level by computing median values. Mean values of these orthogroup-level metrics were used for visualization. All features were z-score transformed for visualization and clustering. Spearman correlations between regional conservation scores and expression-profile correlations were first computed independently for each of the four shark species. In a complementary analysis, gene pairs from the four species were pooled into a single dataset, on which both Spearman correlation and linear regression analyses were performed. Hierarchical clustering was performed using Ward’s method, and a Mantel test was used to assess overall correspondence between conservation and expression feature spaces.

### Upstream motif enrichment

To identify conserved motifs within the 2,000-bp region upstream of exon 1, we analysed duplicated genes from *Chiloscyllium plagiosum*, *Rhincodon typus*, *Scyliorhinus torazame*, *Stegostoma tigrinum*, and *Callorhinchus milii* that were assigned to WGCNA modules significantly enriched in duplicated genes. For each species, upstream regions were extracted relative to the annotated first exon, and 5,000 randomly selected non-duplicated genes per species were used as background. *De novo* motif discovery was performed with STREME (MEME Suite) in DNA mode, and motifs were retained at an enrichment *E*-value < 0.05. For each motif, enrichment of motif sharing among same-module paralog pairs from each functional group was tested against all other same-module paralog pairs using one-sided Fisher’s exact tests (*P* < 0.05, *P* < 0.01, and *P* < 0.001). Tissue-level centered VST expression values were then averaged across motif-carrying duplicated genes for each tissue.

### Single-cell and single-nucleus transcriptomic co-expression network analysis

Single-cell data from *Chiloscyllium plagiosum* comprised 14 tissues and 47 runs from PRJNA1025373 ^22^ and PRJNA1026724 ^12^. STARsolo v2.7.11b generated gene-by-cell matrices and CellBender v0.3.0 removed ambient RNA. CellBender was run for 150 epochs with a false-positive rate of 0.01, learning rate 10^−4^, and no GPU. The expected-cell count was taken from the STARsolo summary (minimum 100); the number of droplets was set per sample to three times the expected-cell count with a minimum of 5,000 and a maximum equal to the number of available barcodes. If the STARsolo TopCells estimate approached the total droplet count, expected cells were re-estimated operationally as the number of barcodes containing ≥500 UMIs. Scater v1.30 computed per-cell QC metrics; lower-tail outliers in total UMI count and detected-gene count were identified independently with isOutlier (nmads = 3, log scale). Barcodes with <100 detected genes, ribosomal fraction >20%, or a scDblFinder v1.16 doublet call (random seed 42; expected doublet rate set to 0.8% per 1,000 retained cells, bounded between 0.5% and 7.6%; samples with <200 retained cells were not doublet-filtered) were removed. For scRNA-seq, cells with >50% mitochondrial reads were excluded, following the threshold retained by MacParland *et al*., 2018 ^77^ after evaluating cutoffs from 10% to 60%. For snRNA-seq, nuclei with >2% mitochondrial reads were excluded. Genes detected in fewer than three cells were excluded. The 2,000 most variable genes were selected per sample using the Seurat v3 method. Counts were then normalized to 10,000 UMIs per cell and log-transformed. For tissues containing multiple samples, batch correction was performed using scVI-tools v1.4.2 on raw counts, with sample as batch, a 30-dimensional latent space, two layers, a negative-binomial likelihood, gene-batch dispersion, a maximum of 400 epochs, early stopping (patience = 20), and random seed 42. For tissues containing a single sample, principal component analysis (PCA) was performed using 50 components. A 30-nearest-neighbor graph was built in the selected integrated space, followed by Leiden clustering at resolution 0.4 and UMAP visualization (minimum distance 0.3). Cluster markers were tested by Wilcoxon rank-sum tests and retained at adjusted *P* < 0.05, fold change ≥ 1.5, and detection fraction ≥ 0.1. Cell types were assigned by manual inspection of marker enrichment, differential expression, UMAP structure, and heatmaps. Single-cell and single-nucleus co-expression networks were constructed for two applications: the 14-tissue *Chiloscyllium plagiosum* single-cell atlas ^12,22^ and the published *Ginglymostoma cirratum* nurse-shark spleen single-nucleus dataset ^21^. For each tissue–cell-type stratum containing at least 50 cells or nuclei, profiles were randomly shuffled (seed 42) and divided into non-overlapping groups of ten. Normalized expression was averaged within each group to generate aggregated profiles, with incomplete groups discarded. This aggregation was used to reduce expression sparsity before gene co-expression analysis Cell populations were annotated independently within each tissue. Annotated cell populations from all 14 tissues were subsequently combined for atlas-wide co-expression analysis using WGCNA in R, yielding the 56 modules. Up to 5,000 genes with the highest variance across aggregated profiles were retained. Pearson correlations were converted to unsigned adjacency values (|r|^^β^), with β selected between 4 and 12 as the first value reaching a scale-free topology R² ≥0.80, or the value maximizing R² otherwise. Topological-overlap dissimilarity was hierarchically clustered using average linkage. Two module-detection approaches were then applied independently to the same networks. First, standard WGCNA in R used Dynamic Tree Cut to identify modules containing at least 20 genes, followed by merging modules with eigengene correlations ≥0.80. Second, a higher-resolution approach replaced Dynamic Tree Cut with fixed-height dendrogram cutting. Heights were tested from 0.995 downwards in steps of 0.005, retaining the first cut yielding at least two modules of ≥20 genes. Modules with mean-expression-profile correlations ≥0.80 were then merged. This procedure yielded approximately twice as many modules as Dynamic Tree Cut, while up to 90% of gene pairs co-clustered in the higher-resolution modules remained co-clustered within the corresponding standard modules. These higher-resolution modules were used for subsequent analyses, including the 56 modules reported for the 14-tissue *C. plagiosum* single-cell atlas. kME was calculated as the Pearson correlation between each gene and the mean expression profile of its assigned module. Module enrichment in immune-, GPCR-, and chromosome-related duplicated genes was evaluated using one-sided Fisher exact tests with Benjamini–Hochberg correction for multiple testing.

### *Stegostoma tigrinum* olfactory GPCR analysis

In *Stegostoma tigrinum*, co-expression analysis of duplicated-gene-enriched sensory modules identified 64 duplicated GPCR genes associated with GPCR and olfactory markers (Fig. S5C), spanning 12 orthogroups. Functional annotation classified these genes as olfactory GPCRs (33 genes, eight orthogroups), class-C VFTM receptors (21 genes, three orthogroups), and muscarinic-like GPCRs (10 genes, one orthogroup). These assignments were further evaluated by domain architecture, transmembrane-helix number, domain length, and pairwise domain sequence identity. Transmembrane helices were predicted with TMHMM, and pairwise domain sequence identity was calculated with Biopython PairwiseAligner in global mode using BLOSUM62, a gap-open penalty of 11, a gap-extension penalty of 0.5, and no terminal-gap penalty. AlphaFold3 models were subsequently compared by Kabsch superposition and domain-level TM-score ^78,79^. Predicted structures were superposed with experimentally resolved reference structures from RCSB/PDB, with reference ligand-binding residues identified from RCSB/PDB and UniProt annotations, to assess conservation and divergence of the predicted ligand-binding pockets.

### *Scyliorhinus canicula* testis proteomic analysis

In *S. canicula* and *S. torazame*, co-expression analysis within duplicated-gene-enriched reproductive modules identified duplicated genes associated with meiotic, synaptonemal-complex, spermatid, and flagellar markers (Fig. S5B). For *S. canicula*, these duplicated genes were mapped through protein-to-gene identifiers to the published proteome of four anatomically ordered testicular zones: A, mitosis; B, meiosis; C, early spermatids; and D, late spermatids ^24^. Zone calls and log_2_ ratios were retained from the source proteomic table.

### *Chiloscyllium plagiosum* somatic hypermutation analysis

In *C. plagiosum*, co-expression analysis within duplicated-gene-enriched immune modules identified duplicated genes associated with B-cell identity, V(D)J recombination, and somatic-hypermutation genes, including AICDA, PAX5, and RAG2 (Fig. S5A). These associations were subsequently examined across the published bamboo shark single-cell atlas ^12,22^ and nurse shark spleen single-nucleus dataset ^21^. Because duplicated genes were coexpressed with AICDA and PAX5 in B cells, the analysis was extended to RAG2 and the related genes DNTT, UNGa, EXO1, and PRDM1a. To visualize the integrated single-cell atlas (Fig. S9B), annotated *C. plagiosum* profiles from all atlas tissues were pooled from log-normalised matrices. Within each tissue, up to 1,000 cells per annotated cell type nearest their centroid in 30-component principal-component space were retained. The combined cells were embedded with UMAP using 2,000 highly variable genes, 30 principal components, 15 nearest neighbours, and minimum distance 0.3. The nurse shark comparison was a qualitative reanalysis of the published spleen single-nucleus profiles.

### NAR-like locus characterization

To identify vNAR-coding loci across 16 chondrichthyan genomes, four *Chiloscyllium plagiosum* IgNAR references ^10^ were used as initial queries in TBLASTN searches (≥40% identity and ≥50% query coverage). Newly identified candidates passing the vNAR curation criteria described below were iteratively added to the query set until no additional compatible loci were detected. Candidate variable exons were assessed for the presence and correct order of FR1, FR2, FR3a, and FR3b. Each framework region covering ≥80% of its length was required to show ≥50% identity to a reference framework and a length within ±2 residues of the reference median. Canonical vNAR cysteines were required at the expected framework positions, following established structural features of vNAR domains ^26,80^. Downstream FR4/J segments were initially identified by TBLASTN at ≥60% identity and ≥70% query coverage. For loci without a linked FR4 hit, genomic sequence extending up to 3,000 bp downstream of the variable exon was translated in all six reading frames and compared with reference FR4 sequences using BLOSUM62; candidates reaching ≥50% of the reference self-score were retained. For each curated NAR-like locus, D segments were identified between V and J using flanking RSS-like heptamers matching the canonical CACAGTG/CACTGTG motifs with ≤1 mismatch at each boundary, relaxed to ≤2 mismatches at one boundary while retaining ≤1 mismatch at the other if no candidate was found. RSSs were independently annotated at the 3‘ end of V, both ends of D, and the 5‘ end of J by searching for heptamer–nonamer pairs separated by 6–30 bp, using CACAGTG/CACTGTG and ACAAAAACC/TGTTTTTGG as reference motifs, respectively. When multiple RSS candidates were found, the pair with the fewest combined mismatches was retained. When RSS candidates had equal mismatch scores, those with spacer lengths closest to the expected 23 bp (V/J) or 12 bp (D) were preferred. For each retained RSS, the heptamer and nonamer sequences, mismatch counts, spacer length, orientation, and distance from the corresponding V, D, or J boundary were recorded. The iterative TBLASTN search identified 391 vNAR variable-exon loci across the 16 chondrichthyan genomes. Each locus was assigned genomic coordinates and a unique identifier of the form Species|scaffold|position|L-index for use in downstream analyses. To classify these loci according to their antigen-receptor genomic context, the ±50-kb region surrounding each vNAR variable exon was searched for immunoglobulin constant domains and T-cell-receptor variable domains. Because RefSeq annotations do not reliably distinguish immunoglobulin and T-cell-receptor domains in chondrichthyans, the domains identified within ±50 kb of NAR-like loci were further classified by molecular phylogeny. Protein sequences of the recovered domains were aligned with curated IgNAR constant-domain (CNAR), IgM constant-domain (IGHM), and TCR variable-domain references using Clustal Omega. Molecular phylogenies were then inferred with FastTree using 1,000 bootstrap replicates, according to NGphylogeny nomenclature. Recovered domains clustering with CNAR, IGHM, or TCR-V references were assigned accordingly. Each NAR-like locus was then classified as IgNAR-associated when associated with an IgNAR constant domain, IgM-associated NAR-like when associated with an IgM constant domain, TCR-associated NAR-like when associated with a TCR-V segment, or isolated when none of these associations was identified. Per-locus classifications are reported. Curated variable domains were analysed with OrthoFinder v3.1.2 together with 10 reference shark IgM, 10 IgW, and 10 IgNAR sequences ^55^. Phylogenies were inferred with the NGPhylogeny.fr One Click workflow using FastTree and 1,000 bootstrap replicates, according to NGphylogeny nomenclature ^81,82^ and were additionally summarized by PCA (Fig. S10B). Time-resolved species trees were constructed for the two largest vNAR orthogroups, and internal-node copy numbers were inferred by minimum parsimony under the stated Dollo assumption. Transcriptional support for the curated loci was assessed using 848 bulk RNA-seq datasets (806 public and 42 in-house). Exact 25-mers tiled from FR1, FR2, FR3a, FR3b, and FR4 on both strands were used to prefilter reads, followed by same-species DIAMOND blastx in more-sensitive mode with ≥90% identity and ≥25% query coverage as an initial read-retrieval threshold. A locus was considered transcriptionally supported when at least one locus-specific retrieved read aligned with ≥95% identity over ≥95% of its length. This final criterion was used to establish transcriptional support for 38.6% of curated NAR-like loci. Final locus interpretation integrated framework organization, canonical cysteine conservation, V–J proximity, intervening D-segment predictions, and RSS architecture, followed by manual curation.

### NAR-like locus upstream motif discovery and category specificity

For each transcriptionally supported NAR-like locus, the 2-kb region immediately upstream of the variable exon was extracted. Loci were analysed separately as IgNAR-associated, IgM-associated NAR-like, TCR-associated NAR-like, or other NAR-like loci. *De novo* motifs were identified for each category with STREME (MEME Suite v5.5.9) ^83^, using the corresponding upstream sequences as targets and upstream sequences from 5,000 randomly selected non-duplicated genes as background. Motif enrichment against this genomic background was tested using one-sided Fisher’s exact tests with Benjamini–Hochberg correction (*q* < 0.05). FIMO ^84^ was used to identify motif occurrences in individual loci (*q* < 0.05). To determine whether each motif was specific to a vNAR category, its frequency was compared between that category and the other three combined using a one-sided Fisher’s exact test. *P* values were Bonferroni-corrected across all motifs tested for category specificity within each analysis (*p*_adj_ = min[p × M, 1]), with *p*_adj_ < 0.05 considered significant. Category-specific motifs were required to be significantly enriched both against the other vNAR categories and against the non-duplicated-gene background.

### Transposable-element-associated duplication of NAR-like loci and associated cassettes

Transposable elements (TEs) associated with vNAR duplication were analysed at two levels: individual NAR-like loci and the larger IgNAR-associated, IgM-associated NAR-like, and TCR-associated NAR-like cassettes. Paralog pairs were defined from species-specific terminal duplication events identified by OrthoFinder. Genomic regions containing each paralog or cassette were extracted and aligned pairwise with BLASTN using -task blastn, -dust no, -max_hsps 1, and -max_target_seqs 1000. The endpoints of the longest alignment spanning the duplicated region were used as inferred duplication boundaries. Repeats at these boundaries were annotated with RepeatModeler v2.0.9 and RepeatMasker v4.2.4. The repeat overlapping each inferred duplication breakpoint, or a repeat directly adjacent to the breakpoint within a 100-bp tolerance, was retained independently for both copies of each paralog pair. Repeats associated with corresponding breakpoints were aligned with BLASTN, and repeat pairs sharing ≥200 bp of aligned sequence were classified as strongly homologous. Repeat orientation was recorded. The ≥200-bp threshold was chosen to identify substantial sequence homology between breakpoint-associated repeats, consistent with the length dependence of homologous recombination ^85^ and the involvement of similarly sized repeats in non-allelic homologous recombination ^86^. Boundary-associated repeats were classified against the vertebrate Dfam 4.0 database and grouped into major TE classes, including CR1/L2, L1 and RTE LINEs, SINEs, LTR elements, and DNA transposons. Sequence similarity among strongly homologous boundary repeats was additionally assessed by all-versus-all BLASTN and within-species permutation tests to evaluate their association with specific vNAR lineages or cassette classes. As a complementary genomic background comparison, 2,000 randomly selected same-species pairs of protein-coding genes, excluding immunoglobulin and T-cell-receptor genes, were examined for shared TE families within ±2 kb of the corresponding genomic boundaries. Unlike the breakpoint-associated ≥200-bp TE-homology analysis (Fig. 4E), this control assessed TE-family proximity without requiring homologous duplication breakpoints. TE enrichment was tested using cluster-robust logistic regression accounting for shared loci, with Benjamini–Hochberg correction. Robustness was assessed using 1,000 non-overlapping pair resamplings and cluster bootstrap confidence intervals.

### *Chiloscyllium plagiosum* AICDA identification, discrimination and phylogeny

AICDA (AID) orthologues were identified across chondrichthyans and outgroup vertebrates by searching the human AID protein sequence with blastp (*E*-value ≤ 1 × 10^-5^, max_target_seqs 10) against the proteomes of 37 vertebrate genomes; the best hit per species was retained by bitscore. Candidate sequences recovered by the searches were subsequently classified against a human APOBEC reference set ^87,88^. For species without a proteome-level AID hit, the corresponding genome was searched directly with TBLASTN (-evalue 1 × 10^-10^, -max_target_seqs 5, -max_hsps 1). Hits were retained at *E*-value ≤ 1 × 10^-10^, query coverage ≥50%, and identity ≥30%, and the highest-bitscore hit was retained. The recovered AID protein sequences were aligned and a molecular phylogeny was inferred with the NGPhylogeny.fr One Click workflow using FastTree and 1,000 bootstrap replicates ^81,82^. The conserved cytidine-deaminase and catalytic-motif domains were highlighted, and the catalytic-pocket residues were annotated following King *et al*., 2015 ^89^.

### *Chiloscyllium plagiosum* AICDA structural modelling and substrate docking

The three-dimensional structure of *C. plagiosum* AID was predicted with AlphaFold3 and compared with experimentally resolved human AID structures PDB 5JJ4 ^90^ and PDB 5W0U ^91^. Equivalent residues were identified by sequence alignment, including the catalytic glutamate E59 in *C. plagiosum* AID, corresponding to E58 in human AID. PDB 5JJ4 was used for structural superposition, while the AID–dCMP complex PDB 5W0U provided the experimentally resolved substrate-binding geometry. Structural similarity was quantified using TM-score and residue-level Cα distances, and catalytic-pocket conservation was assessed from the geometry of Zn²⁺-coordinating residues and the catalytic glutamate relative to human AID. For substrate docking, the dCMP ligand from PDB 5W0U was converted to 2‘-deoxycytidine by phosphate removal, protonated, and locally optimized using AutoDock Vina v1.2.5. Docking was performed within a 16-Å cubic box centred on the experimentally defined substrate-binding site (--local_only, seed 42). Optimization of the crystallographic pose preserved the experimental cytosine-base geometry, with an RMSD of 0.78 Å across eight cytosine-base heavy atoms (N1, C2, N3, C4, C5, C6, O2, and N4), matched by atom name in the native receptor coordinate frame without additional fitting. Substrate-groove electrostatics were compared among species using the formal charges of ionisable residues within 12 Å of the catalytic centre. Structural models and active sites were visualized in PyMOL.

### Bamboo shark AICDA cloning and recombinant protein production

Total RNA was extracted from *Chiloscyllium plagiosum* spleen and reverse-transcribed into cDNA. The complete AICDA coding sequence was obtained by 5‘ and 3‘ RACE using the SMARTer RACE 5‘/3‘ Kit (Clontech, 634859) with primers AID-GSPF1 (5‘-GATTACGCCAAGCTTTCGGGCCCACGCCGAGGTGGTCTT-3‘) and AID-GSPR1 (5‘-GATTACGCCAAGCTTCGGGGTCGGACTGGGCATCATGACC-3‘). RACE products were sequenced and assembled to reconstruct the AICDA transcript. Wild-type AICDA and the catalytic E59A mutant were cloned into a modified pcDNA3.4 vector carrying an N-terminal MBP tag and expressed in Expi293F cells for 60 h using PEI MAX ^28^. Cells were lysed in 20 mM HEPES pH 7.5, 150 mM NaCl, 5 mM MgCl3, 10% glycerol, 0.2 mg ml^-5^ DNase I, 1 mM DTT, and 1 mM PMSF by six cycles of probe sonication (10 s on, 30 s off; 20% amplitude). Lysates were clarified at 45,000 × g for 45 min at 4 °C, and MBP–AICDA was purified from the supernatant using amylose resin (NEB, E8021S). Purified proteins were quantified by Bradford assay and assessed by SDS–PAGE (Fig. S12B).

### AICDA deamination assay and enzyme kinetics

Recombinant *C. plagiosum* AICDA activity was measured using a single-stranded DNA substrate containing central cytosines (5‘-TTTTGCAATTCACAATTGCAAAA-3‘) ^28^. Reactions were performed in 10 µl containing 0.1 µM AICDA, 20 mM HEPES pH 7.4, and 1 mM DTT at 37 °C. Following incubation, reactions were heat-inactivated at 95 °C for 10 min. Deaminated cytidines were processed with 5 U uracil-DNA glycosylase for 1 h at 37 °C followed by 150 mM NaOH at 95 °C for 15 min. Products were resolved by 15% urea-denaturing PAGE, stained with SYBR Gold, imaged using a ChemiDoc system, and quantified from product and substrate band intensities (Fig. S12C). Michaelis–Menten kinetics were determined at 11 ssDNA concentrations from 10 to 1,000 nM, with three independent measurements per concentration. Product formation was quantified after 10 min, within the experimentally established linear reaction interval, and converted from femtomoles to concentration using the 10-µl reaction volume. Initial rates were calculated as product concentration divided by reaction time and fitted by nonlinear least squares to v_0_ = V_max_[S]/(K_m_ + [S]) using scipy.optimize.curve_fit, with K_m_ constrained to 1–5,000 nM. Catalytic turnover was calculated as k_cat_ = V_max_/[E], using an enzyme concentration of 100 nM, and catalytic efficiency as k_cat_/K_m_. Fits with R² < 0.15 were excluded from kinetic comparisons. AICDA activity was additionally measured across pH (6.8–8.8), temperature (15–35 °C), NaCl (0–900 mM), TMAO (0–2 M), and urea (0–1.5 M). For these comparisons, initial rates were measured at 80, 200, and 600 nM substrate in triplicate and fitted independently for each condition using nonlinear Michaelis–Menten regression (1 ≤ K_m_ ≤ 5,000 nM; 0 < V_max_ ≤ 10^5^ nM min^-1^). Fits with R² < 0.15 were excluded from kinetic comparisons, and standard errors were calculated from independent fits to the three replicate series. Differences among experimental conditions were assessed using Kruskal–Wallis tests followed by Dunn’s post-hoc tests with Holm correction for multiple comparisons.

### AICDA deamination of full-length vNAR ssDNA

Full-length vNAR ssDNA substrates were generated by linear-amplification PCR using a biotinylated primer and purified by streptavidin capture, adapted from Wang *et al*., 2023 ^28^. The sense-strand substrate sequence was 5‘-AGAGTGAGTGTGGATGTAGATTTACTCAATGGGTTGAACAAACACCGACAACGACAACAAAGGAGGCAGGCGAATCACTGACCATCAATTGCGTCCTAAAAGGTTCCAGCTATGCATTGTGTAACACGTACTGGTATTTCACAAAAAAGGGCGCTACAAAGAAGGAGAGCTTATCAAATGGCGGACGATACGCGGAAACAGTGAACAAGGCATCAAAGTCCTTTTCTTTGCGAATTAGTGACCTAAGAGTTGAAGACAGTGGTACATATCACTGTAAAGCGTATACACAATACAG-3‘, and the antisense-strand substrate sequence was 5‘-AGAGTGAGTGTGGATGTAGACTTACCAGGTTTCACAGTCAGAATGGTGCCGCCTCCTTCATAATAGTCATCACAGTCCAATTCCAGCTAGTATAACAGTAAGTCAACCAGCTGTATTGTGTATACGCTTTACAGTGATATGTACCACTGTCTTCAACTCTTAGGTCACTAATTCGCAAAGAAAAGGACTTTGATGCCTTGTTCACTGTTTCCGCGTATCGTCCGCCATTTGATAAGCTCTCCTTCTTTGTAGCGCCCTTTTTTGTGAAATACCAGTACGTGTTACACAATGCATA-3‘. Linear amplification was performed for 80 cycles using TransStart FastPfu polymerase, and biotinylated ssDNA was isolated with Dynabeads MyOne C1 streptavidin beads. Deamination reactions contained 100 nM vNAR ssDNA, 200 nM wild-type or E59A AICDA, 20 mM HEPES pH 7.4, 150 mM NaCl, and 1 mM DTT in 10 µl. Wild-type AICDA was assayed for 5, 10, and 20 min, with an additional 300-nM condition at 10 min; E59A and no-enzyme controls were analysed in parallel. Reactions were performed at 37 °C and terminated at 95 °C for 10 min. Products were amplified with PfuTurbo Cx HotStart High-Fidelity DNA Polymerase (Agilent, 600410), indexed by a second PCR, and subjected to paired-end sequencing (2 × 301 bp) on an Illumina MiSeq i100 platform.

### Analysis of AICDA-induced vNAR mutations

The full-length vNAR1 substrate was analysed in both sense and antisense orientations under wild-type *C. plagiosum* AICDA, E59A, and no-enzyme conditions. For each condition and strand orientation (sense and antisense), six independent enzymatic reactions were performed. Reactions were pooled in two groups of three before library preparation, generating two independently indexed sequencing libraries per strand orientation and four libraries per condition. Paired-end reads were trimmed by 6 nt at the 5‘ end and aligned to the corresponding substrate with Bowtie2 in end-to-end sensitive mode (--score-min L,-1,-0.6). Mutation calls required MAPQ ≥20, base quality ≥30, and ≥100 reads at the analysed position. Sense- and antisense-strand data were subsequently mapped to a common reference orientation. Mutation frequencies after 20 min with wild-type AICDA were compared independently with the E59A and no-enzyme controls using one-sided Fisher’s exact tests with Benjamini–Hochberg correction across positions. Robust AICDA-sensitive sites were additionally defined by ≥3-fold enrichment over E59A in at least two of the four wild-type conditions (5 min, 10 min, 10 min at 300 nM, and 20 min). Significant C/G positions were annotated according to WRC/GYW and AGCT sequence motifs. Enrichment of 5-mer sequence contexts was tested against all C/G positions using one-sided Fisher’s exact tests with Benjamini–Hochberg correction. Mutation rates across experimental conditions were compared using two-sided Mann–Whitney U tests, with four sequencing-library observations per condition (two sense and two antisense).

### IgNAR repertoire variability at bamboo shark AICDA hotspots

Immune-repertoire sequencing data were obtained from Wei *et al*., 2021 ^10^, comprising 49 PBMC samples from six *C. plagiosum* individuals collected from 0 to 45 weeks after GFP immunization. Productive reads were retained when they contained an in-frame V–J rearrangement with assigned V and J genes and a CDR3 of ≥15 bp, an operational length filter informed by non-model-species repertoire analysis ^92^. Reads were assigned to the *C. plagiosum* IgNAR1–IgNAR4 loci by 10-mer matching against the corresponding germline V exons, following established k-mer-based immunoglobulin assignment strategies ^93^. A minimum match score of 5% of V-region 10-mers was used as an initial signal threshold. Locus assignment was then determined by requiring the best-matching locus to exceed the second-best locus by ≥10 percentage points. Because 10-mers shared between the two loci contribute equally to both scores, this ≥10-percentage-point margin reflects the contribution of locus-specific 10-mers. Reads failing either criterion were discarded. Clonotypes were defined by V gene, J gene, CDR3 amino-acid sequence, and CDR3 length. Clonotypes sharing the same V gene, J gene, and CDR3 length were grouped into clonal lineages by single-linkage clustering based on normalized CDR3 nucleotide Hamming distance, following established B-cell clonal-family inference approaches ^93^. A permissive threshold of ≤15% was used to accommodate the divergent shark IgNAR repertoire. Clonotypes supported by a single read were excluded from lineage analyses. For sequence-variability analysis, V regions were globally aligned to the corresponding germline V exon by Needleman–Wunsch alignment (match, +1; mismatch, −1; gap, −2). Nucleotide substitutions were called at each aligned position and classified by substitution type. The local 5-nt sequence context was used to identify WRC/GYW and AGCT AICDA-associated motifs on both strands. Positional nucleotide variability was quantified as read-weighted Shannon entropy at each aligned V-region position.

### Clonotype-resolved longitudinal vNAR diversification

Longitudinal vNAR diversification was analysed independently for each shark. Reads were partitioned into FR1, CDR1, FR2, HV2, FR3a, HV4, FR3b, CDR3, and FR4. FR1–FR3b sequences were compared with the corresponding germline V exon, FR4 with the germline J exon, and CDR3 with the corresponding clonotype consensus sequence. V-region comparisons required ≥80 nt of aligned sequence and ≥70% nucleotide identity. The 80-nt requirement provided a minimum informative sequence length comparable to that used in recent B-cell clonal-sequence analyses ^94^, whereas the 70% identity threshold was used as a permissive lower bound to retain diverged immunoglobulin while accommodating divergent IgNAR sequences. Substitutions were quantified independently at each sampling time point by region and classified according to AGCT and WRC/GYW AICDA-associated sequence motifs; longitudinal mutation frequencies therefore represent timepoint-specific variation. For cumulative curves, distinct mismatch C/G positions detected at each timepoint were retained at subsequent timepoints. Longitudinal clonotypes were required to occur at every sampled time point with ≥5 supporting reads per time point; the five-read minimum was used to limit the contribution of low-support PCR and sequencing variants, consistent with recent single-domain-antibody repertoire analyses ^95^. For each shark, these clonotypes were ranked by the slope of V(D)J mutation frequency against sampling week, providing a quantitative measure of mutation accumulation over time consistent with longitudinal B-cell lineage analyses based on increasing sequence divergence with sampling time ^96^. The ten clonotypes with the largest positive slopes were retained for detailed longitudinal analysis. AICDA-associated diversification was quantified as mutation frequency at AGCT and WRC/GYW sites relative to non-hotspot C/G positions.

### Longitudinal analysis of GFP-binding vNAR lineages

The seven GFP-binding vNARs characterized by Wei *et al*., 2021 ^10^ were mapped to the longitudinal IgNAR repertoire using their CDR3 amino-acid sequences. Candidate sequences were required to have the same CDR3 length and differ by no more than two amino acids from the corresponding GFP-binding vNAR, following CDR3-based repertoire clustering approaches ^94^. Six GFP-binding vNARs yielded reconstructable IgNAR1 lineages, which were independently reconstructed within each shark using sequences sharing the same IgNAR locus, V gene, J gene, and CDR3 length. V-region variants supported by ≥2 reads were retained. Lineage sequences were aligned to the corresponding germline IgNAR sequence, and germline-rooted maximum-likelihood trees were inferred with FastTree under the GTR model. Sequence diversification was quantified relative to germline across sampling time points and resolved by mutation position and sequence context. Mutations were classified as G/C substitutions within WRC/GYW or AGCT AICDA-associated motifs, G/C substitutions outside these motifs, or A/T substitutions. Mutation frequencies were normalized to the number of available nucleotide sites in each sequence-context class.

## Supplementary materials

**Fig. S1.**
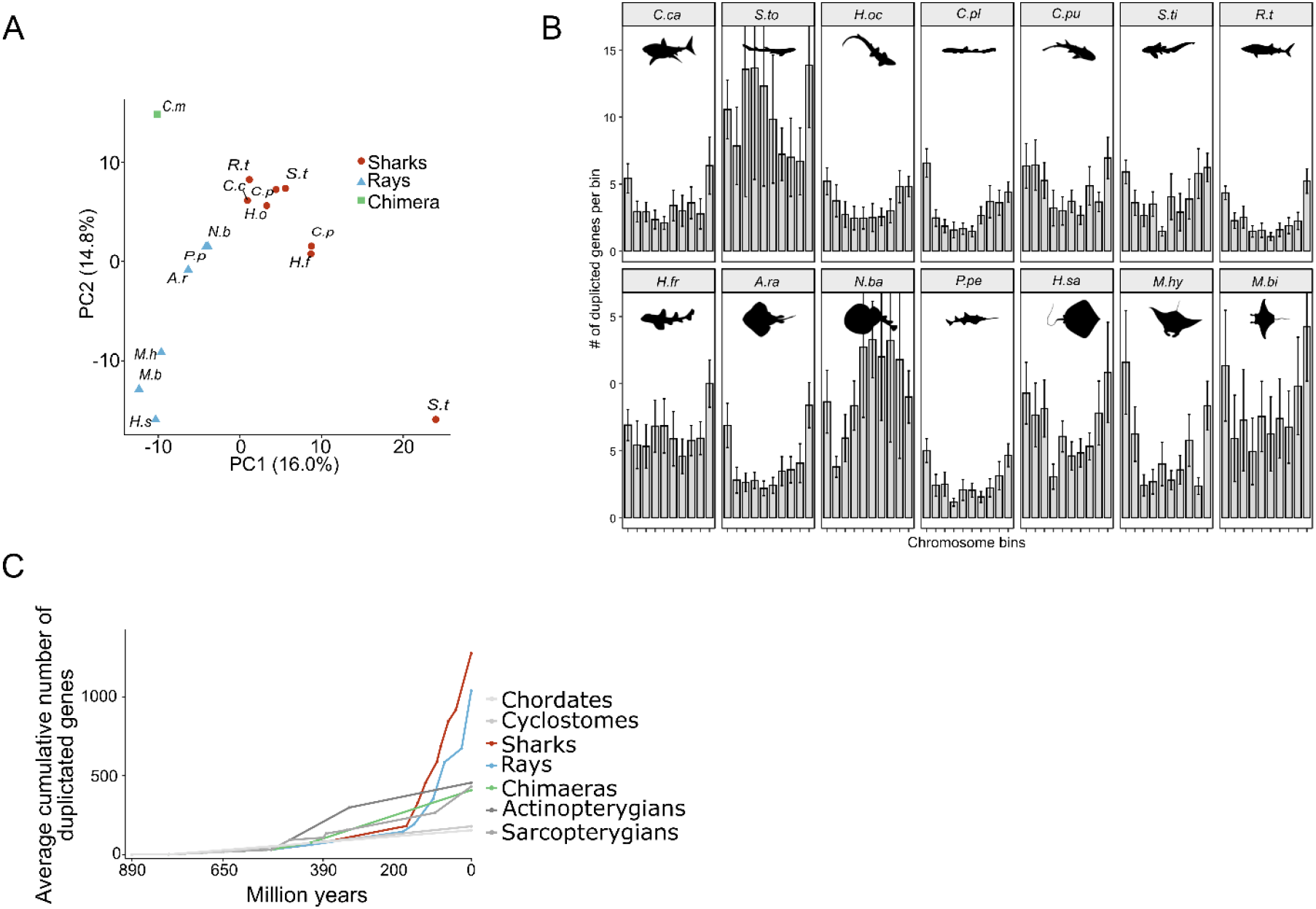
Phylogenetic and chromosomal distributions of duplicated genes. (A) PCA of species-level duplicated-gene profiles separated chimaeras, sharks, and rays. (B) Duplicated genes were enriched in terminal chromosome bins in sharks and rays, except *N. bancroftii* and *S. torazame*. (C) Cumulative duplicate counts showed greater contributions of immune-, GPCR-, and DNA-related families in sharks and rays. Species abbreviations: *C.mi*, *Callorhinchus milii*; *C.ca*, *Carcharodon carcharias*; *S.to*, *Scyliorhinus torazame*; *H.oc*, *Hemiscyllium ocellatum*; *C.pl*, *Chiloscyllium plagiosum*; *C.pu*, *Chiloscyllium punctatum*; *S.ti*, *Stegostoma tigrinum*; *R.ty*, *Rhincodon typus*; *H.fr*, *Heterodontus francisci*; *A.ra*, *Amblyraja radiata*; *N.ba*, *Narcine bancroftii*; *P.pe*, *Pristis pectinata*; *H.sa*, *Hypanus sabinus*; *M.hy*, *Mobula hypostoma*; *M.bi*, *Mobula birostris*. ***, *P* ≤ 0.001.

**Fig. S2.**
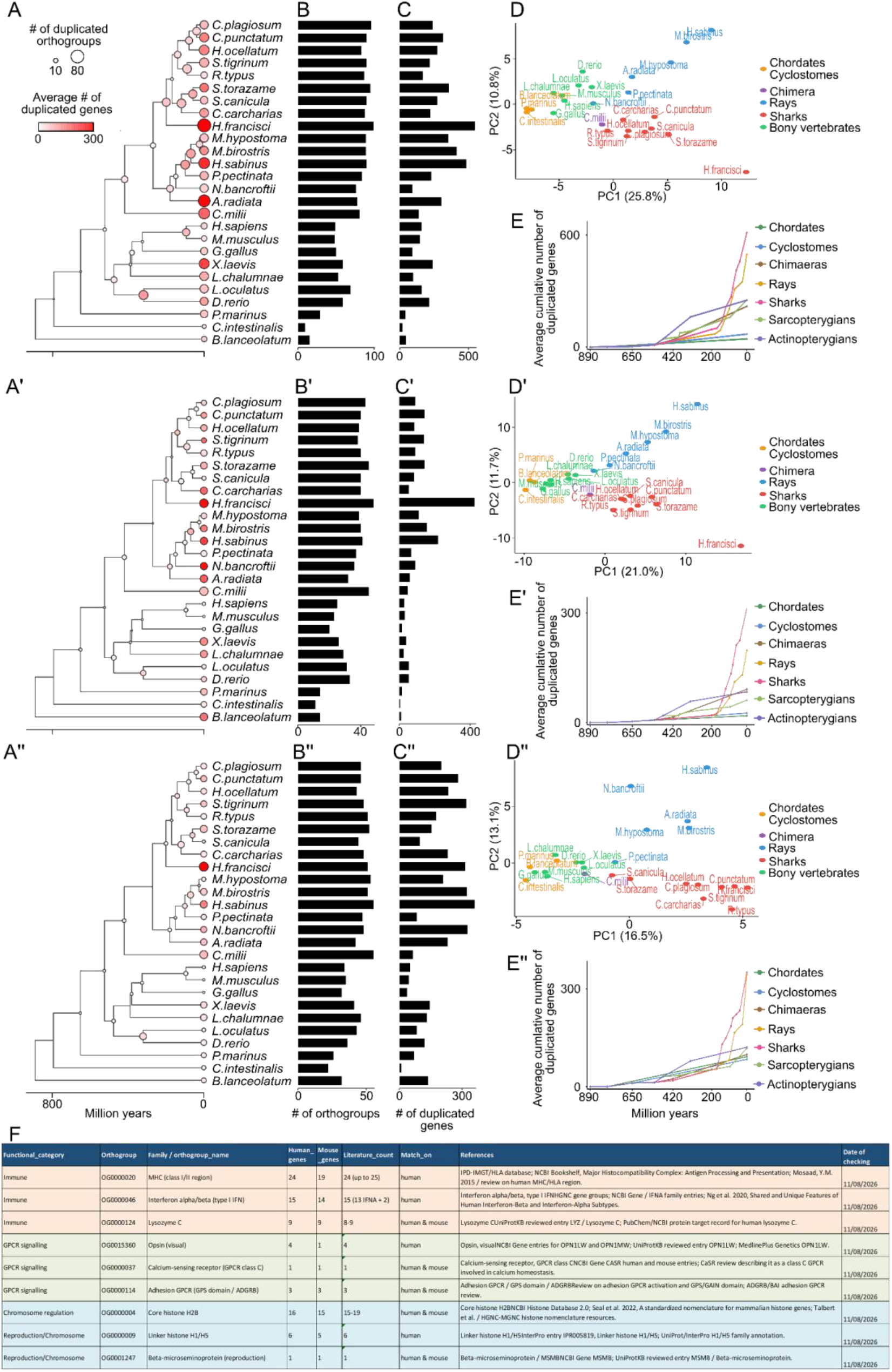
Enrichment of immune, GPCR, and chromosome-related duplicated families. Among expanded orthogroups, 210 were classified as immune-related, GPCR-related, or chromosome-related. (A) These orthogroups contained more duplicated genes in cartilaginous fishes than in comparison chordates. Enrichment was apparent in (B) numbers of orthogroups containing duplicates and (C) total duplicated-gene counts. (D) PCA separated species profiles by phylogenetic lineage. (E) Cumulative counts highlighted shark and ray expansions. (F) Manual comparison of representative families with curated human and mouse annotations supported orthogroup assignments and copy-number estimates.

**Fig. S3.**
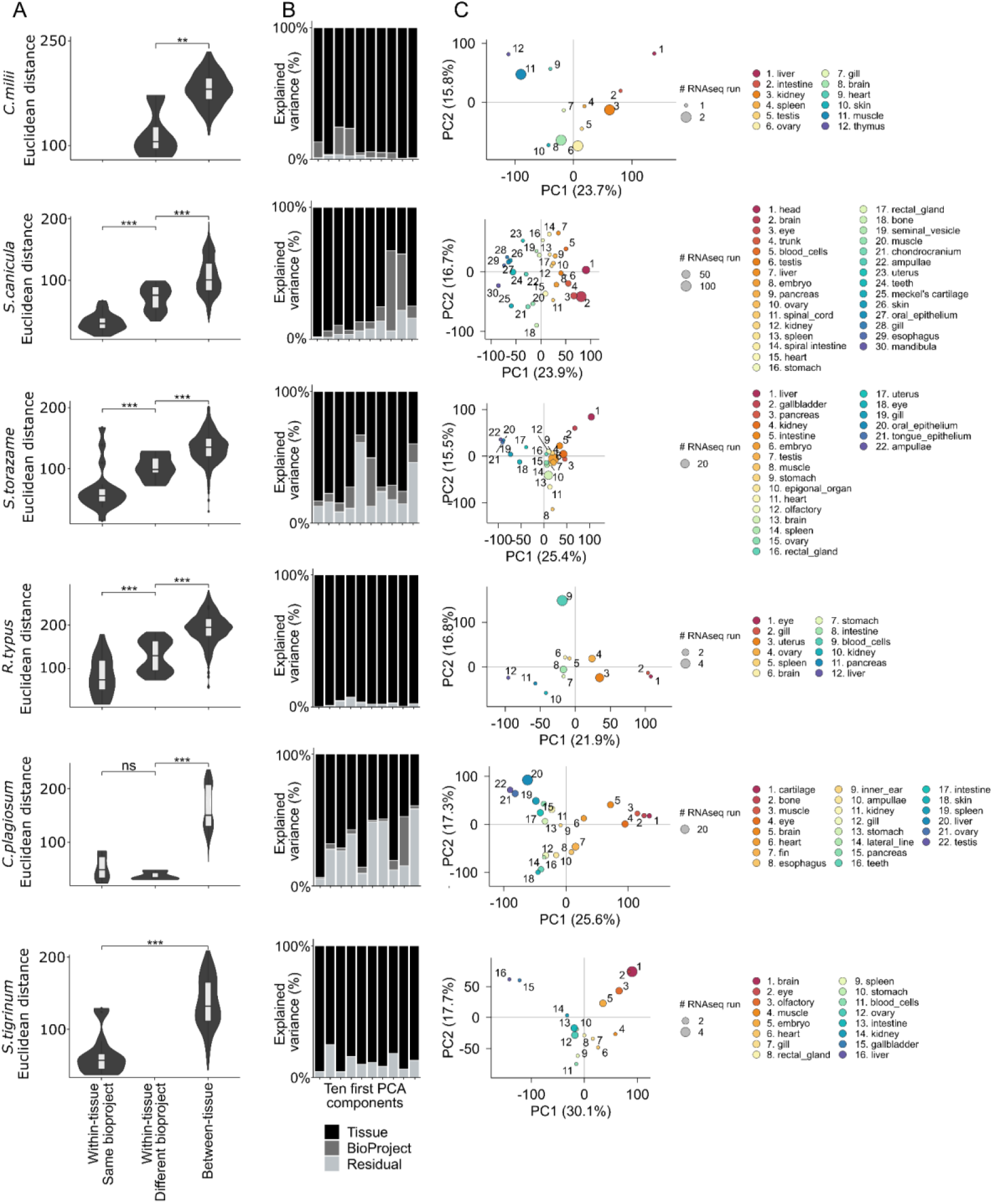
Cross-project normalization preserves tissue-specific RNA-seq structure. (A) Euclidean distances between different tissues exceeded distances between the same tissue across independent BioProjects after normalization. (B) PCA attributed most variation to tissue identity rather than BioProject origin. Residual variance exceeded BioProject-associated variance. (C) Tissue-level PCA clustered functionally related tissues, supporting cross-BioProject normalization.

**Fig. S4.**
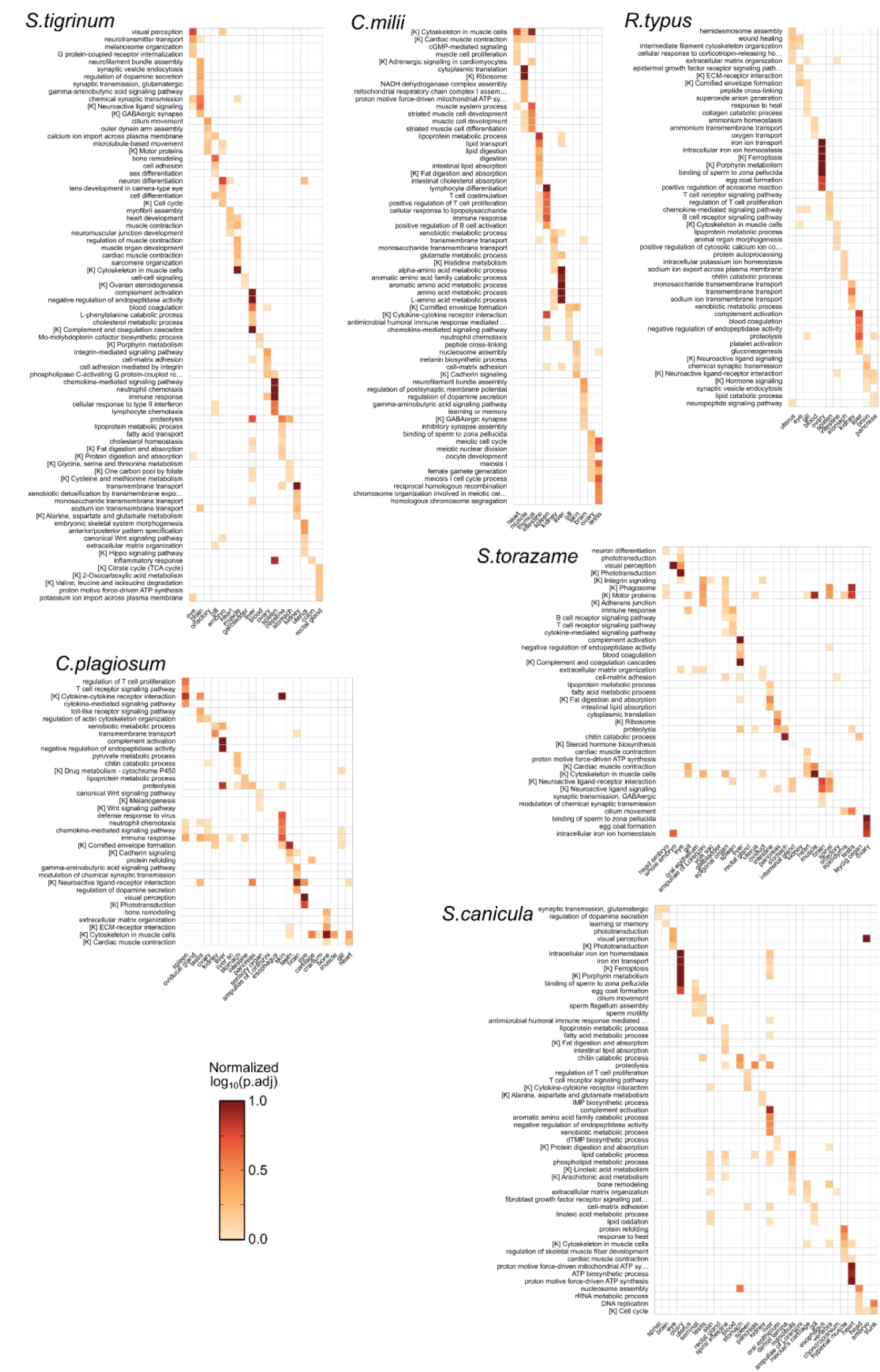
Functional annotation validation of normalized tissue transcriptomes. Tissue-specific genes were selected from variance-stabilized RNA-seq matrices using Tau (*τ* ≥ 0.85), retaining the 300 most tissue-specific genes per tissue. GO and KEGG enrichment used enrichGO and enrichKEGG with human ortholog symbols mapped to org.Hs.eg.db, or enricher with species-specific KEGG annotations and NCBI gene2go for LOC/GeneID-based genes. Displayed terms met fold enrichment ≥1.5 and count ≥2. Coherent tissue-specific enrichments supported cross-BioProject normalization.

**Fig. S5.**
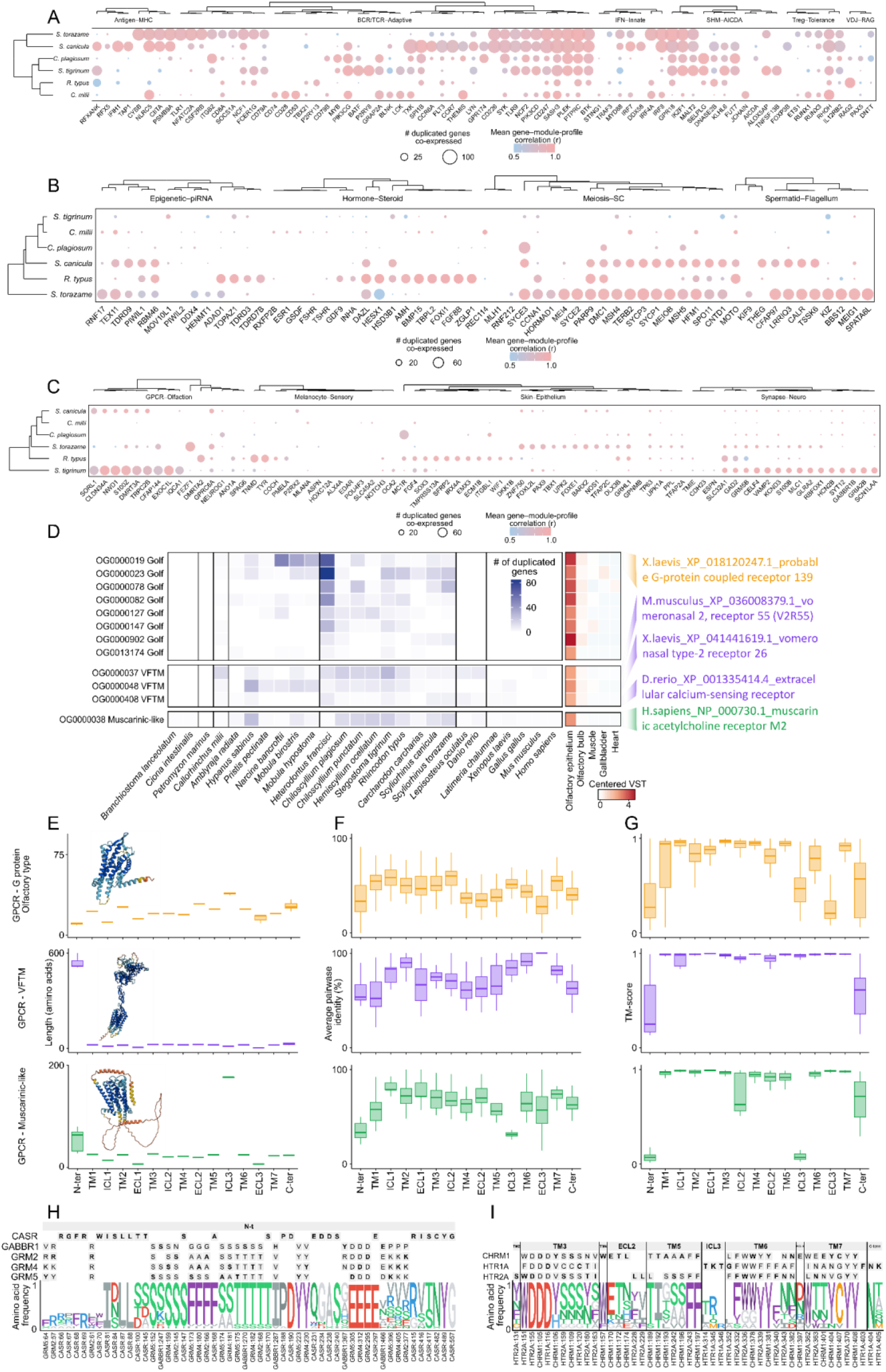
Duplicated genes coexpress with immune, reproductive, and sensory markers. (A) Immune WGCNA modules from Fig. 2C were analyzed using genes with module-profile correlation ≥0.50 (legacy kME). Coexpression of duplicates with somatic-hypermutation and V(D)J anchor genes was found only in *C. plagiosum*. (B) Coexpression of duplicated genes with meiotic, synaptonemal-complex, spermatid-differentiation, and flagellar marker genes within reproduction-related WGCNA modules of *S. torazame* and *S. canicula*. (C) Coexpression of duplicated genes with GPCR and olfactory marker genes within sensing-related WGCNA modules of *S. tigrinum*. (D) Across 26 chordates, corresponding GPCR orthogroups were more expanded in sharks and rays. The five *S. tigrinum* tissues with the highest expression are shown. (E) Domain architectures and lengths supported the classification of duplicated GPCRs into olfactory, VFTM, and muscarinic-like receptors. (F) Pairwise sequence identities further supported these GPCR classifications. (G) AlphaFold 3 structural comparisons supported the predicted GPCR group assignments. (H) Comparison with experimentally resolved cryo-EM or X-ray structures revealed conserved ligand-binding pocket residues in VFTM receptors. (I) Equivalent structural comparisons showed conserved ligand-binding pocket residues in muscarinic-like receptors.

**Fig. S6.**
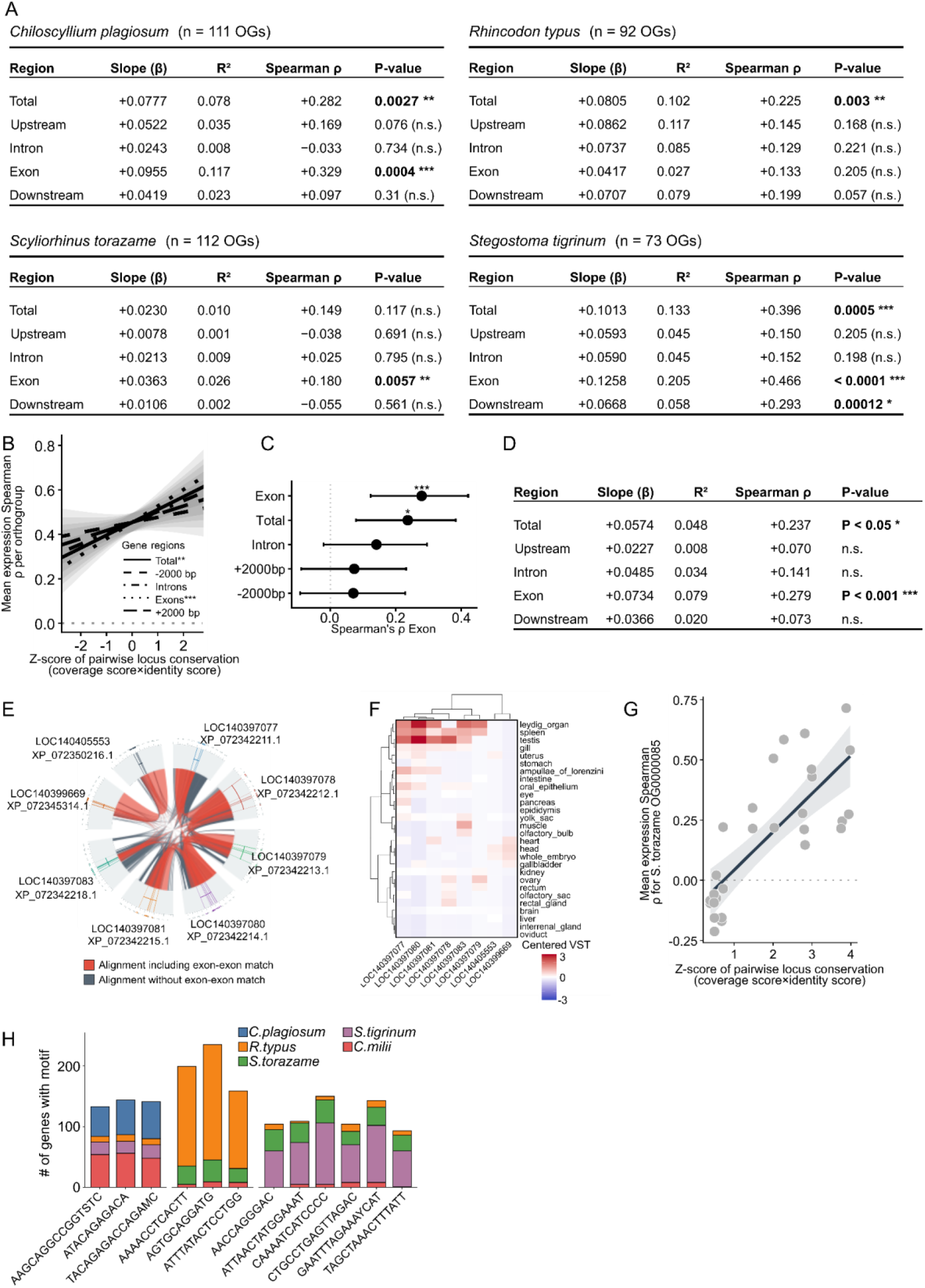
Paralog sequence conservation and tissue-expression similarity. (A) Species-specific linear regression and Spearman statistics (slope, R², *ρ*, and *P*). (B–D) Analyses repeated on pooled paralog pairs from *C. plagiosum*, *R. typus*, *S. torazame*, and *S. tigrinum*, relating expression-profile similarity to conservation of exons, introns, whole loci, 2-kb upstream, and 2-kb downstream regions. (E) Genomic alignments of paralogues from the representative *S. torazame* scavenger receptor cysteine-rich type 1 orthogroup (OG0000085), showing conserved regions identified at *E*-value ≤ 1 × 10^-4^, sequence identity ≥ 60%, and alignment length ≥ 100 bp. (F) Tissue-expression profiles of the corresponding *S. torazame* paralogues. (G) Linear regression relating pairwise locus sequence conservation to paralogue tissue-expression-profile similarity within OG0000085. (H) Species-level counts of immune-, reproductive-, and sensory-related duplicated genes carrying conserved motifs within the 2-kb region upstream of the first exon.

**Fig. S7.**
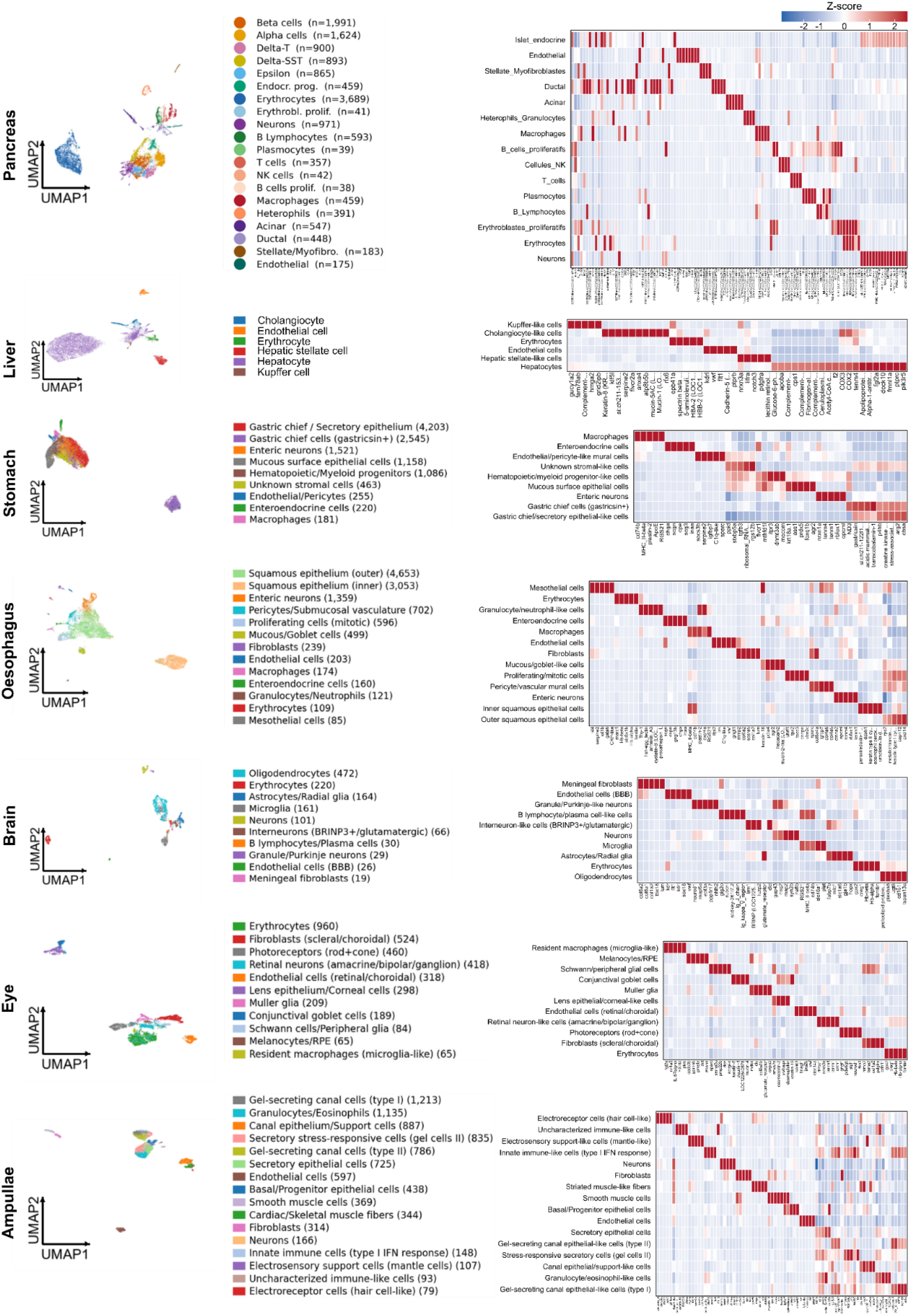
*C. plagiosum* single-cell annotations across the first seven tissues. UMAPs of cell populations from the first seven *C. plagiosum* tissues, with marker-gene heatmaps supporting assigned cell identities.

**Fig. S8.**
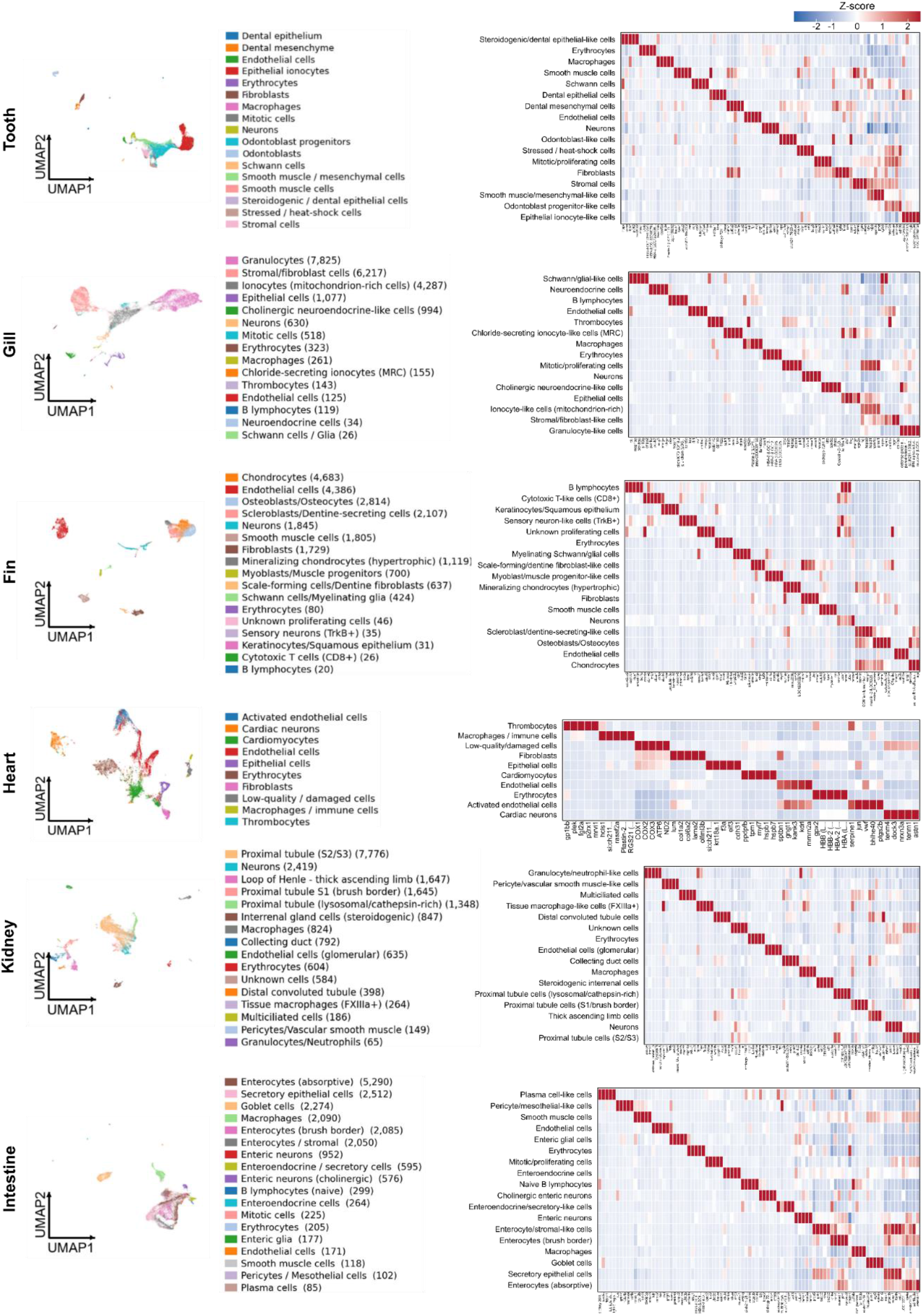
*C. plagiosum* single-cell annotations across six additional tissues. UMAPs and representative marker-gene heatmaps show annotated cell populations in six additional tissues. The spleen dataset is shown separately in Fig. S9A.

**Fig. S9.**
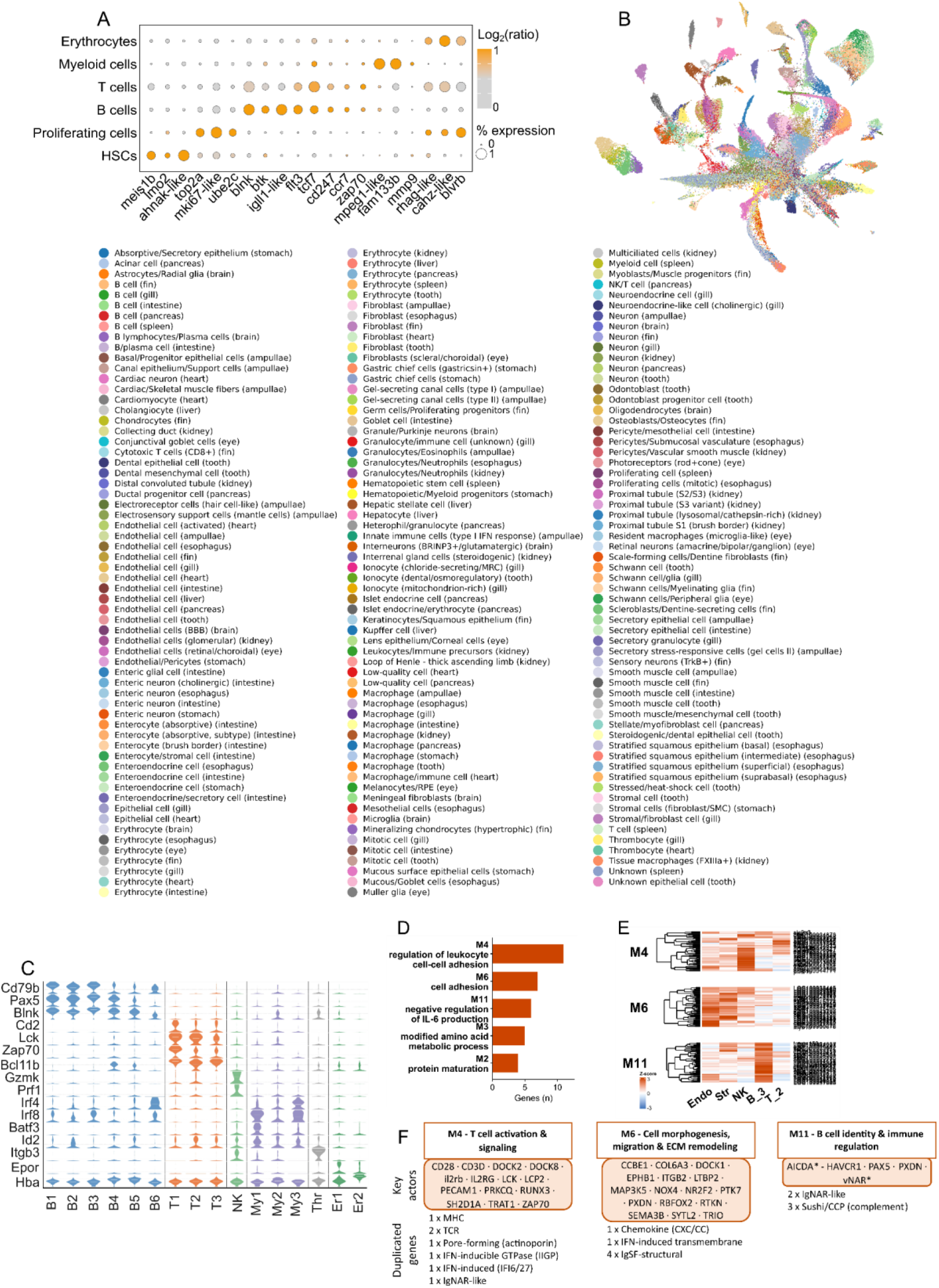
Reanalysis of *C. plagiosum* and nurse-shark immune-cell atlases. (A) Reanalysis of published *C. plagiosum* single-cell data, from Li *et al*., 2025 and Wu *et al*., 2024, recovered immune profiles reported by Wang *et al*., 2024. (B) UMAP of 14 *C. plagiosum* tissues, with up to 1,000 cells per cell type, colored by tissue and annotation. (C) Reanalysis of nurse-shark spleen single-nucleus data recovered published profiles. (D) Five WGCNA modules were enriched in duplicated genes, with 4 to 11 duplicated genes each. (E) Modules M4, M6, and M11 showed preferential expression in NK cells, endothelial cells, stromal cells, or the B-cell subpopulation B_3. (F) In the B_3-enriched module, PAX5 co-expressed with three duplicated sushi/CCP-domain genes and two NAR-like duplicated genes. AICDA and canonical vNAR expression in nurse-shark B cells (asterisks) was established previously by RNA-FISH/RNAscope Matz *et al*., 2023, not inferred from this co-expression analysis.

**Fig. S10.**
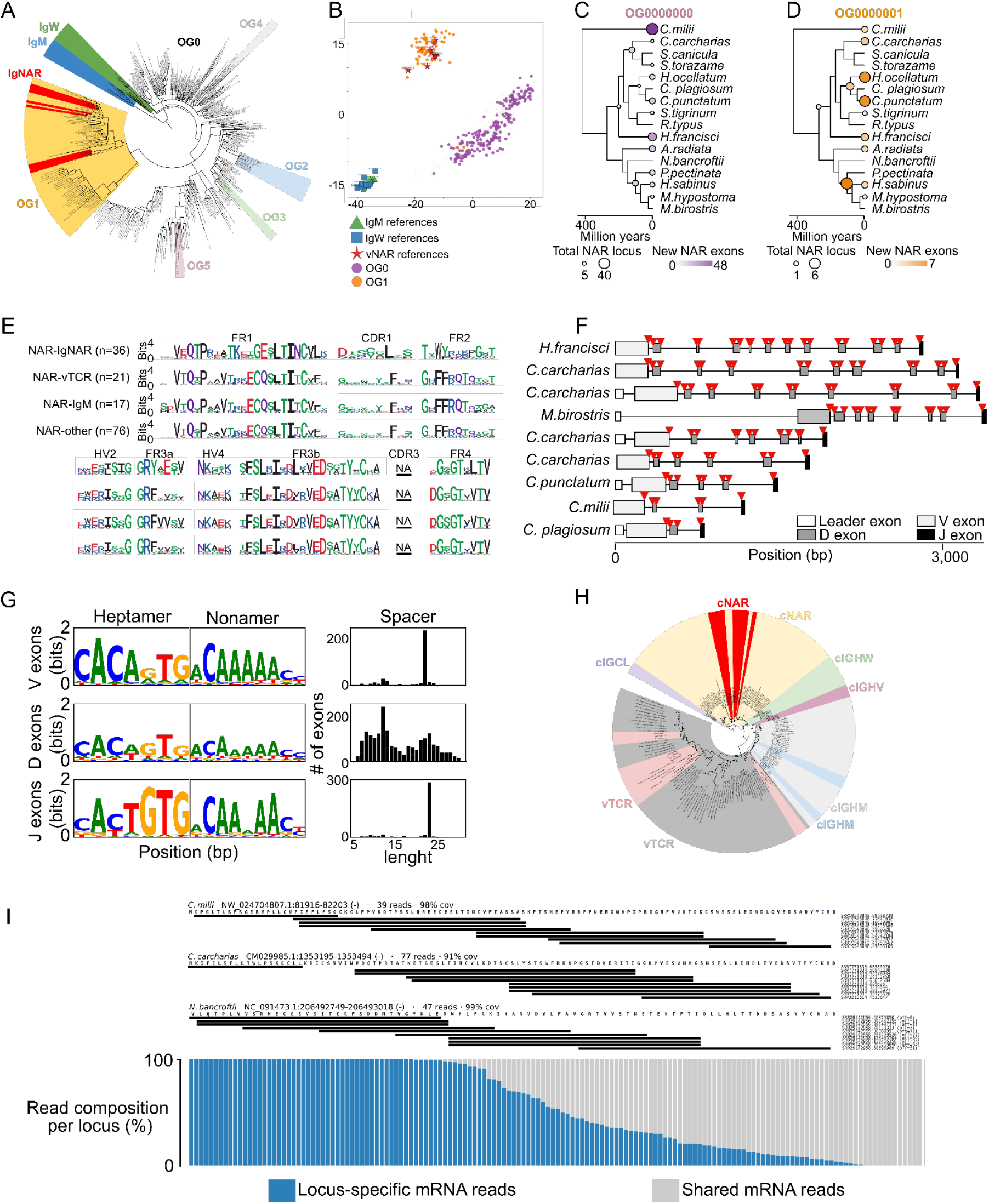
Phylogeny, genomic organization, and sequence features of the NAR-like locus family. (A) Phylogeny of 391 NAR-like variable domains (FR1–FR3a) resolved the IgNAR-containing OG1 and predominantly non-IgNAR OG0 lineages, distinct from IgM and IgW. (B) PCA separated OG0 and OG1. Phylogenetic tree mapping of vNAR exon duplication showed that 76.4 ± 8.6% of inferred vNAR duplication events were species-specific across the OG0 (C) and OG1 (D) lineages. (E) Expressed vNAR architectures diverged chiefly in CDR1 and FR2. (F) Predicted V, D (one to ten), and J segments were annotated across loci. Representative examples are shown. (G) V/J recombination signal sequences retained heptamer and nonamer motifs and modal spacers of 22 and 23 bp. D signals were more degenerate, with spacer lengths peaking at 12 and 23 bp. (H) Domains within ±50 kb classified loci as IgNAR-, IgM-, or TCR-associated, or unassociated. (I) Representative loci had locus-specific RNA-seq reads aligned at ≥95% identity over ≥95% of read length.

**Fig. S11.**
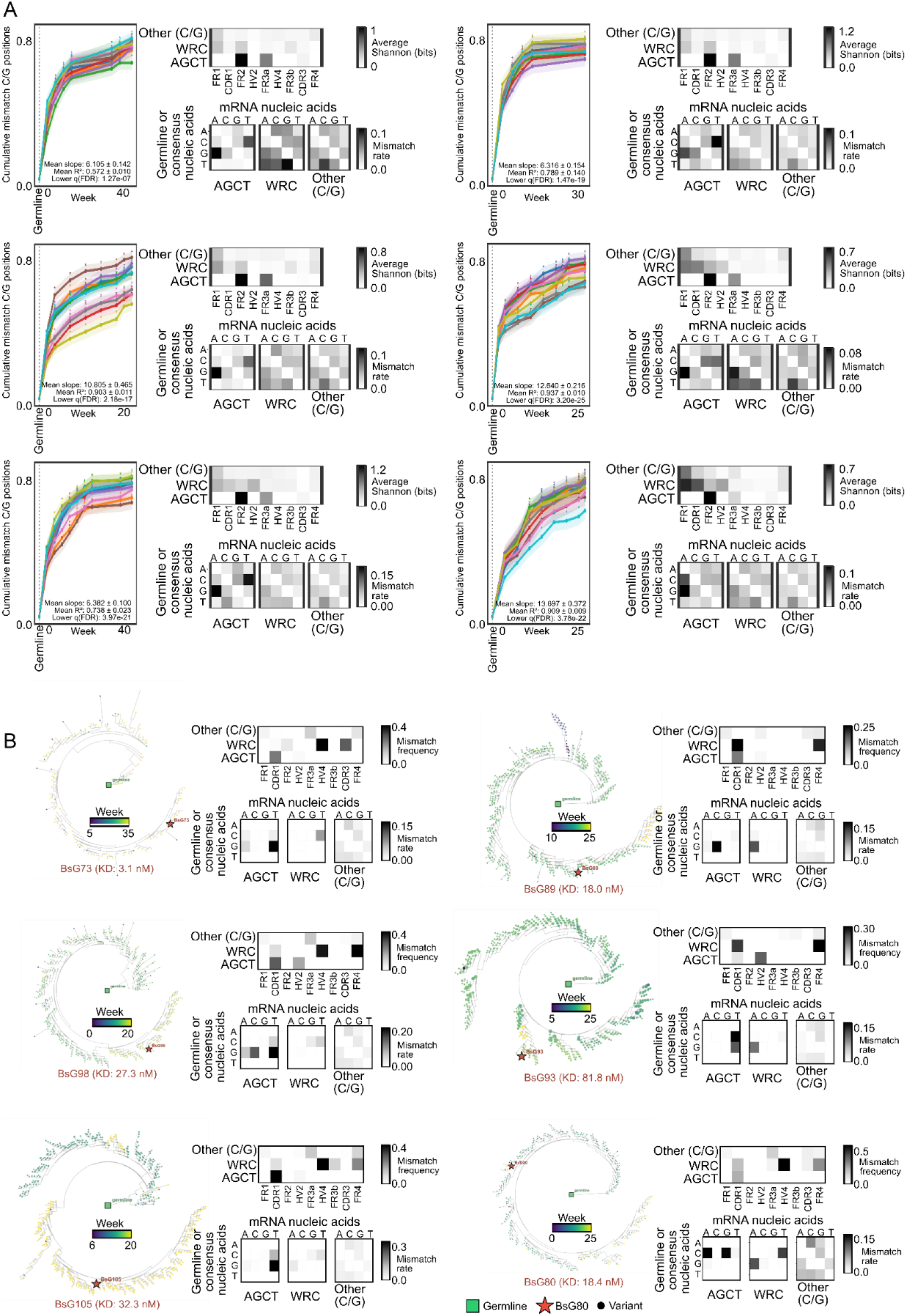
Longitudinal vNAR variation in immunized *C. plagiosum*. (A) Region- and motif-specific variation in persistent clonotypes across six immunized *C. plagiosum*. (B) Six germline-rooted sequence families related to GFP-binding vNAR references with measured dissociation constants (KD) showed diversification across sampling times. Published repertoire and binding data were from Wei *et al*., 2021.

**Fig. S12.**
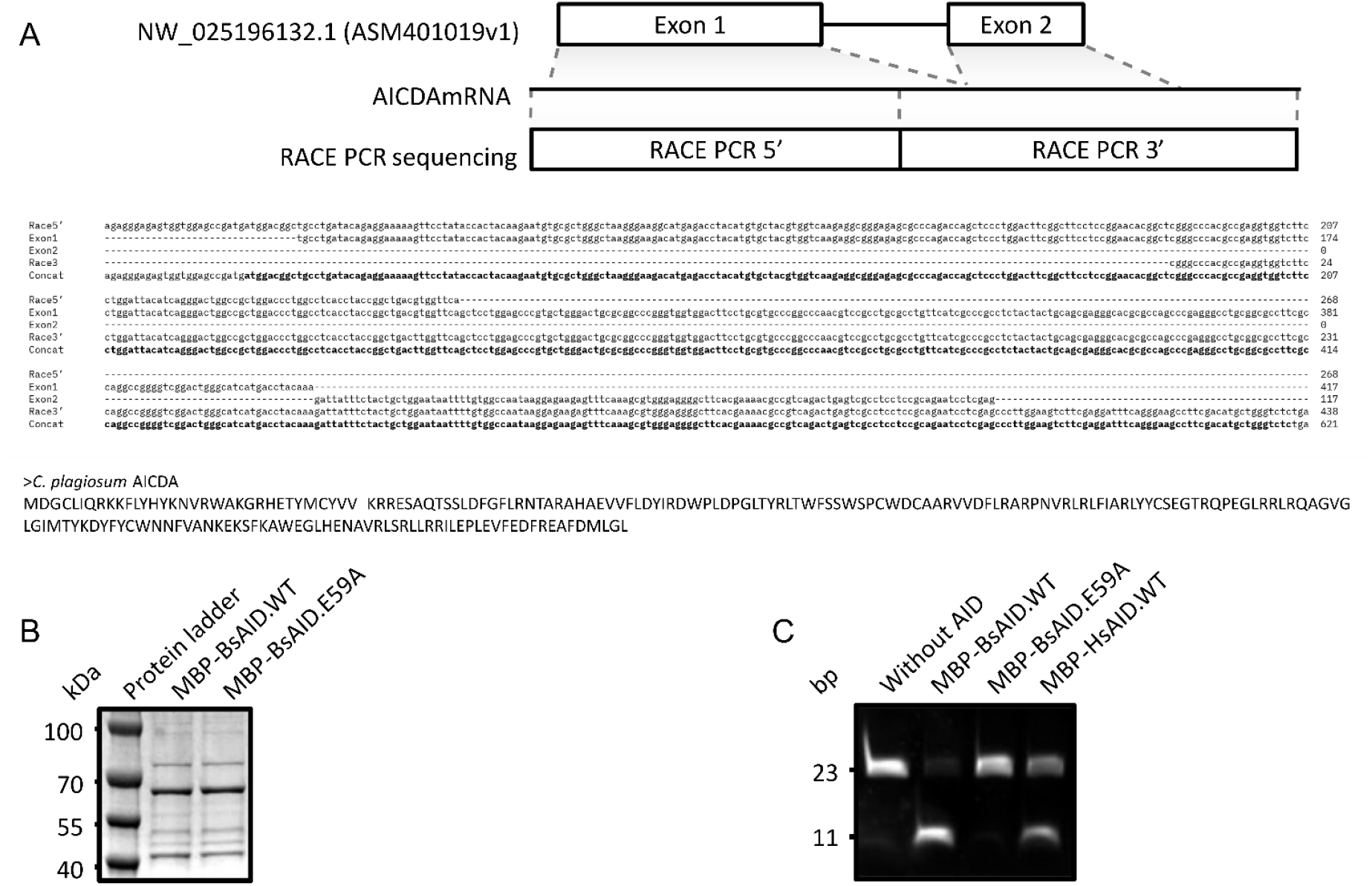
*C. plagiosum* AICDA transcript validation and enzymatic assay controls. (A) The *C. plagiosum* AICDA locus was identified in assembly ASM401019v1 by TBLASTN with human AICDA (BAB12721.1). Full-length mRNA was resolved by 5‘ and 3‘-RACE. Exons 1 and 2 of scaffold NW_025196132.1, RACE fragments, concatenated sequence (bold), and translated protein are shown. (B) Coomassie-stained SDS–PAGE verified purified *C. plagiosum* wild-type and catalytically inactive E59A AICDA. (C) Representative short-substrate deamination gel showing the 23-nt undeaminated substrate and the 11-nt cleavage product generated after deamination. MBP–HsAID.WT (human AID) was included as a positive control and showed a cleavage pattern comparable to that of MBP–BsAID.WT (bamboo shark AID).

